# Cell-type-specific reorganization of striatal neuronal ensemble dynamics in the Parkinsonian state

**DOI:** 10.64898/2026.12.08.766895

**Authors:** Hyun Kyung Chung, Seung Min Baek, Chanhee Jeong, Horim Shin, Jinkyu Lee, Jun Seok Kim, Jun Ho Park, Yeonghye Kim, Hyung Jin Choi, Jung Hwan Shin

**Affiliations:** Department of Biomedical Science, Seoul National University College of Medicine, Seoul, Republic of Korea; Department of Neurology, Seoul National University Hospital, Seoul National University College of Medicine, Seoul, Republic of Korea; Inha University College of Medicine, Incheon, Republic of Korea; National University of Singapore, Singapore; Department of Anatomy and Cell Biology, Seoul National University Hospital, Seoul National University College of Medicine, Seoul, Republic of Korea

**Keywords:** Parkinson’s disease, striatum, dopamine depletion, cholinergic interneurons, parvalbumin interneurons, behavioral-state encoding, optogenetics

## Abstract

**Background:** Dopamine depletion disrupts striatal circuitry and produces the characteristic motor deficits of Parkinson’s disease (PD). Although striatal neuronal ensembles encode distinct behavioral states through coordinated activity of projection neurons and interneurons, how dopamine depletion differentially alters these cell-type-specific representations remains poorly understood.

**Methods:** We performed longitudinal *in vivo* calcium imaging of choline acetyltransferase (ChAT)-expressing interneurons, parvalbumin (PV)-expressing interneurons, D1- and A2a-expressing spiny projection neurons (SPNs) in freely moving mice before and after unilateral 6-hydroxydopamine lesions. Behavioral-state encoding, directional tuning, and population decoding were quantified across locomotor behaviors. To establish causality, we implemented behavior-contingent closed-loop optogenetic inhibition of ChAT interneurons during stop behavior.

**Results:** Dopamine depletion altered cell-type-specific ensemble dynamics throughout the dorsal striatum but produced distinct computational deficits across neuronal populations. ChAT interneurons showed the greatest vulnerability, exhibiting profound impairment of behavioral-state encoding, loss of stop-related representations, and behavioral decoding reduced to chance level. In contrast, D1- and A2a-SPNs largely preserved movement-direction representations despite reduced ensemble organization, whereas PV interneurons selectively lost directional tuning and population-level decoding accuracy. Finally, closed-loop inhibition of ChAT interneurons locked to stop onset increased time spent moving and shortened stop-to-move latency in parkinsonian mice. Randomly timed inhibition also shortened stop-to-move latency but did not increase time spent moving, whereas continuous inhibition produced no significant change in either measure.

**Conclusions:** Dopamine depletion selectively degrades behavioral representations across striatal cell types, with preferential impairment of behavior-state encoding in ChAT interneurons and directional fidelity in PV interneurons. These findings reframe parkinsonian striatal dysfunction as a disruption of cell-type-specific neural computations and identify behavior-state-dependent inhibition of striatal cholinergic interneurons as a potential strategy for alleviating parkinsonian motor symptoms.

## INTRODUCTION

The basal ganglia support voluntary movement, action selection and reinforcement learning, and their dysfunction underlies major motor and cognitive manifestations of Parkinson’s disease (PD).^1,2^ Striatal neuronal ensembles encode diverse aspects of behavior, including behavioral states and movement direction.^3–7^ Dopamine depletion profoundly alters striatal circuit function, and previous evidence suggests that these changes involve coordinated alterations in population dynamics across projection neurons and interneurons, potentially disrupting the integration of sensorimotor, motivational and value-related information.^1,8^ However, how dopamine depletion reorganizes these representations across distinct striatal cell types remains poorly understood.

Previous studies have shown that dopamine depletion alters striatal activity at multiple levels: it changes activity patterns and coordination within direct- and indirect-pathway SPN ensembles,^5^ affects the intrinsic properties and dopaminergic regulation of choline acetyltransferase (ChAT)-expressing interneurons,^9,10^ and disrupts locomotor encoding and interactions among spiny projection neurons (SPNs), interneurons and local field-potential oscillations.^11^ More recent studies have identified differential changes in sensory and movement representations across SPN pathways^12^ and reduced movement responsiveness in ChAT interneurons following dopamine depletion.^13^ These findings establish that dopamine loss alters both neuronal activity and its relationship to behavior. However, it remains unclear whether distinct striatal cell types show shared or selective impairments in the population-level encoding of behavioral states and movement direction.

Here, we addressed this question using longitudinal, cell-type-specific calcium imaging in the dorsal striatum of freely moving mice before and after dopamine depletion. We compared behavioral-state encoding and movement-direction tuning across direct- and indirect-pathway SPNs, ChAT interneurons, and parvalbumin (PV)-expressing interneurons. Finally, we used behavior-contingent closed-loop optogenetics to test whether temporally precise, cell-type-specific stimulation could ameliorate parkinsonian motor deficits.

## RESULTS

### Cell-type-specific neural imaging and behavioral profiling in baseline and dopamine-depleted parkinsonian states

To examine cell-type-specific neural activity during spontaneous behaviors, we performed longitudinal in vivo calcium imaging in ChAT-Cre, PV-Cre, D1-Cre, and A2a-Cre mice. Mice were injected with a Cre-dependent calcium indicator (AAV1-hSyn-FLEX-jGCaMP8f-WPRE) and implanted with a GRIN lens targeting the dorsal striatum (Figure 1A). Following 6–8 weeks of recovery, baseline activity was recorded during free exploration in an open-field arena, followed by unilateral 6-hydroxydopamine (6-OHDA) injection into the medial forebrain bundle (MFB) and repeated recordings in the parkinsonian state (Figure 1A, B). Dopamine depletion was confirmed by reduced striatal tyrosine hydroxylase (TH) immunoreactivity across all four lines (Figure 1C, D). Parkinsonian mice exhibited increased spontaneous ipsilateral rotations and robust contralateral rotations following apomorphine administration, confirming unilateral dopamine depletion and comparable lesion severity across groups (Figure 1E–H).

**Figure 1.**
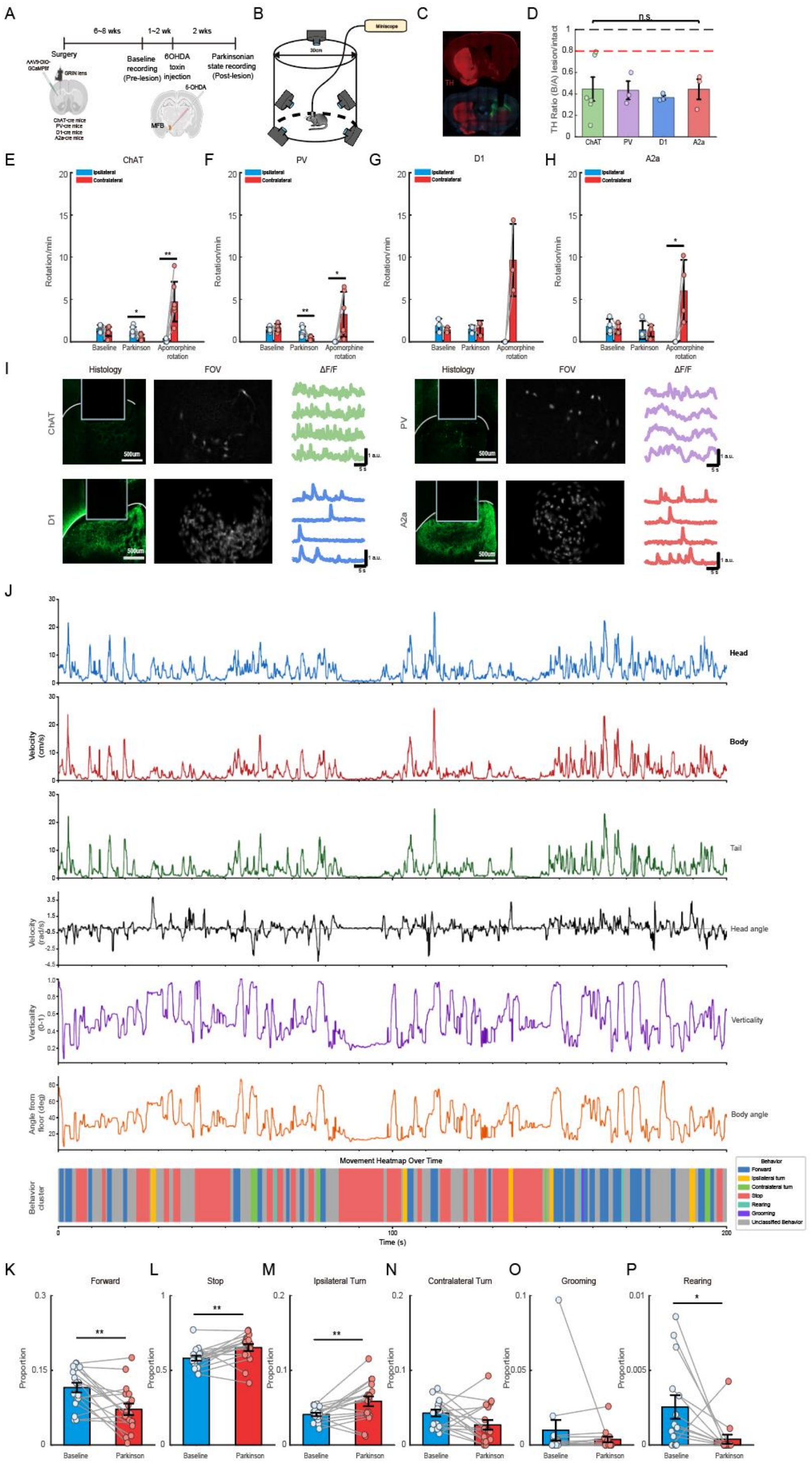
Behavioral characterization of the unilateral 6-OHDA Parkinson’s disease model and behavioral state classification. **A-B**, (A) Experimental workflow. (B) Open field arena. **C-D**, (C) Validation of dopaminergic lesions. Representative tyrosine hydroxylase (TH) immunostaining of the striatum. (D) Quantification of the TH intensity (lesioned/intact hemisphere) confirmed successful dopamine depletion in all four transgenic mouse lines. **E-H**, Apomorphine-induced rotation test. Ipsilateral and contralateral rotations per minute were measured during baseline, Parkinsonian, and apomorphine-injected state. All four mouse lines (ChAT, PV, D1, and A2a) exhibited significantly increased contralateral rotations following apomorphine administration, confirming successful unilateral dopamine depletion. **I**, Representative histological images, fields of view (FOVs), and corresponding calcium transients (ΔF/F) from each mouse line. **J**, Representative kinematic and behavioral profile from a single recording session. From top to bottom: head, body, and tail velocities (top-view DLC tracking, cm/s); head angular velocity (rad/s); body-axis verticality (spinview tracking); body angle relative to the floor (spinview tracking, degrees, 90° = vertical); and a behavior raster depicting classified behavioral states, including forward locomotion, ipsilateral turn, contralateral turn, stop, grooming, and rearing. **K-P**, Behavioral state comparison between baseline and Parkinsonian states. The proportions of forward locomotion (K), stop (L), ipsilateral turn (M), contralateral turn (N), grooming (O), and rearing (P) are shown. Compared with baseline, parkinsonian mice showed significantly reduced forward locomotion, contralateral turn and rearing, together with increased stop and ipsilateral turn. Grooming remained unchanged. Data are presented as mean ± s.e.m. Statistical significance was determined using paired two-tailed t-tests. *P < 0.05, **P < 0.01, ***P < 0.001, ****P < 0.0001.

Calcium signals were reliably detected in all four cell types during free behavior (Figure 1I). D1- and A2a-SPNs were densely represented, whereas ChAT and PV interneurons were relatively sparse. Interneurons exhibited predominantly tonic activity, whereas SPNs showed sparse, phasic transients (Figure 1I). Behaviors were classified into seven categories: forward locomotion, stop, ipsilateral turn, contralateral turn, grooming, rearing, and unclassified (Figure 1J; see Methods and Supplementary Figure 1). Dopamine depletion reduced time spent in forward locomotion (P = 0.0074), contralateral turn (P = 0.011), and rearing (p = 0.034), while increasing stop (P = 0.0021) and ipsilateral turn (P = 0.0019). Grooming remained unchanged (P > 0.05; Figure 1K–P).

### Cell-type-specific neural dynamics across behavioral states

In the baseline state, all four neuronal populations exhibited distinct behavior-related activity patterns (Figure 2A–D). ChAT and PV interneurons were activated during forward locomotion and turning but suppressed during stopping (Figure 2A, B, E, F). In contrast, D1- and A2a-SPNs were activated during forward locomotion and suppressed during stop, with opposing responses to turning direction: decreased activity during ipsilateral turns and increased activity during contralateral turns (P < 0.001; Figure 2C, D, G, H).

**Figure 2.**
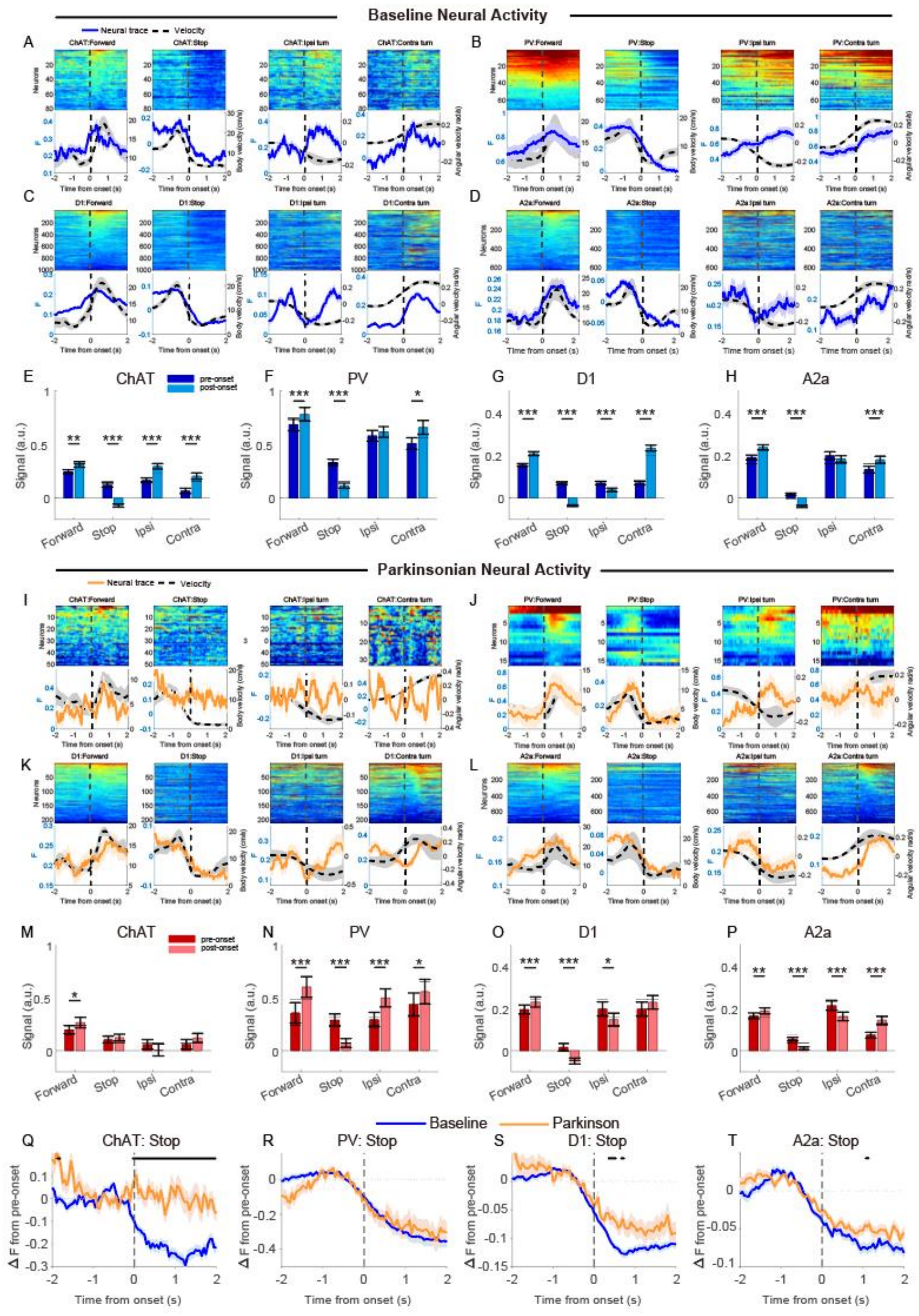
Cell type-specific neural dynamics during spontaneous motor behaviors in the baseline and in parkinsonian mice. **A–D**, Representative population calcium activity aligned to the onset of forward locomotion, stopping, ipsilateral turn, and contralateral turn in the baseline state for ChAT (A), PV (B), D1 (C), and A2a (D) neuronal populations. For each behavior, upper panels show heat maps of calcium activity across individual neurons, and lower panels show population-averaged calcium signals. Blue traces indicate mean calcium activity, with shading representing the s.e.m. Black dashed traces indicate body velocity during forward locomotion and stopping, or angular velocity during ipsilateral and contralateral turn, plotted against the right y-axis. Vertical dashed lines indicate behavioral onset (time 0). **E–H**, Quantification of mean neuronal activity before and after behavioral onset in the baseline state for ChAT (E), PV (F), D1 (G), and A2a (H) neuronal populations. Dark and light blue bars indicate pre-onset and post-onset activity, respectively. **I–L**, Corresponding event-aligned population calcium activity in the 6-hydroxydopamine-lesioned parkinsonian state for ChAT (I), PV (J), D1 (K), and A2a (L) neuronal populations. Orange traces indicate mean calcium activity, with shading representing the s.e.m. Black dashed traces indicate the corresponding behavioral parameter. **M– P**, Quantification of mean neuronal activity before and after behavioral onset in the parkinsonian state for ChAT (M), PV (N), D1 (O), and A2a (P) neuronal populations. Dark and light red bars indicate pre-onset and post-onset activity, respectively. For panels E–H and M–P, error bars represent the s.e.m. **Q–T**, Direct comparison of stop-aligned calcium dynamics between baseline and parkinsonian states in ChAT (Q), PV (R), D1 (S), and A2a (T) neuronal populations. Traces are expressed as changes in fluorescence relative to pre-onset activity. Blue and orange traces indicate baseline and parkinsonian states, respectively, with shading representing the s.e.m. Vertical dashed lines indicate stop onset. Horizontal bars above the traces denote intervals showing significant between-state differences (paired t-test). Data are presented as mean ± s.e.m. *P < 0.05, **P < 0.01, ***P < 0.001.

After dopamine depletion, these activity patterns were differentially altered across cell types (Figure 2I–P). ChAT interneurons lost significant modulation during stop and both turn behaviors, whereas PV interneurons and both SPN populations largely retained their baseline activity profiles (Figure 2I–L, M–P). Notably, ChAT interneurons exhibited sustained hyperactivity following stop onset in the dopamine-depleted state, contrasting with their suppression in the baseline state (P < 0.01; Figure 2Q). This difference persisted across stop bouts of varying durations (≥2, 4, 6, or 10 s; Supplementary Figure 2). By contrast, PV interneurons and both SPN populations showed comparable stop-related activity across states (Figure 2R–T). Analyses of longitudinally tracked neurons further confirmed these findings (Supplementary Figure 3).

### Dopamine depletion preferentially disrupts behavior-related functional clusters in ChAT interneurons

To identify behavior-related functional ensembles, we quantified calcium activity changes following the onset of forward locomotion, stop, ipsilateral turn, and contralateral turn for each neuron. These responses were combined into four-dimensional vectors and classified using k-means clustering. The optimal cluster number (k = 2–6) was determined by the mean silhouette score, and clusters were visualized using t-distributed stochastic neighbor embedding (t-SNE; Supplementary Figure 4A; see Methods).

ChAT and PV interneurons each exhibited two distinct activity clusters (k = 2; Supplementary Figure 4B, C). Type 1 neurons showed increased activity during forward locomotion, ipsilateral and contralateral turn but decreased activity during stop, whereas type 2 neurons showed minimal behavioral modulation. Following dopamine depletion, the proportion of type 2 ChAT neurons significantly increased (P = 1.9 × 10⁻⁵, Cramér’s V = 0.40), whereas PV neurons showed only a trend toward the opposite pattern (P = 0.069, Cramér’s V = 0.17).

D1- and A2a-SPNs each exhibited three clusters (k = 3; Supplementary Figure 4D, E). Types 1 and 2 resembled those identified in interneurons, whereas type 3 exhibited direction-dependent activity, with decreased responses during ipsilateral turn and increased responses during contralateral turn. Dopamine depletion significantly reduced the proportion of type 1 neurons and increased that of type 2 neurons in both populations. However, these changes were associated with small effect sizes (D1: P = 3.1 × 10⁻⁴, Cramér’s V = 0.11; A2a: P = 0.0048, Cramér’s V = 0.088), indicating comparatively modest alterations relative to ChAT interneurons. Together, these findings demonstrate that dopamine depletion preferentially disrupts behavior-related functional organization in ChAT interneurons, with comparatively weaker effects on PV interneurons and SPNs.

### Dopamine depletion impairs behavioral-state encoding in ChAT interneurons

To assess the effects of dopamine depletion on behavioral-state encoding, we performed linear discriminant analysis (LDA) to decode behavior-related calcium activity (Figure 3A). We examined two decoding tasks: behavior discrimination, which distinguished neural responses among forward locomotion, stop, ipsilateral turn, and contralateral turn, and behavior identification, which distinguished activity associated with each behavior from randomly selected time points.

**Figure 3.**
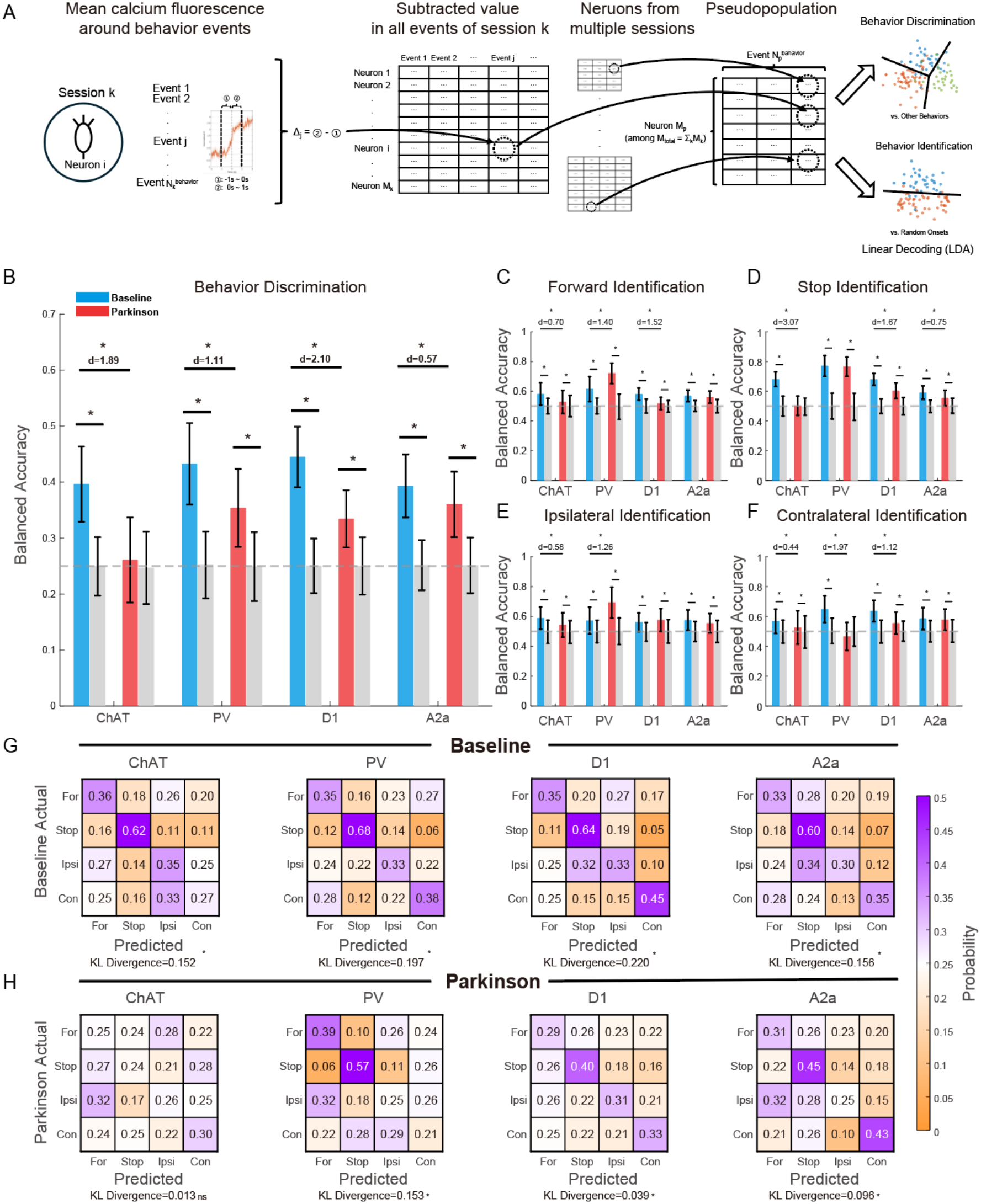
Decoding motor behavior from dorsal striatal neural activities in the baseline and parkinsonian states. **A**, Construction of linear population decoder using pseudopopulation generation **B**, Behavior discrimination decoding performance of the four cell types **C-F**, Behavior identification decoding performance of the four cell types: forward locomotion (C), stop (D), ipsilateral and contralateral turn (E and F, respectively). Blue and red bars indicate baseline and parkinsonian states. Gray bars indicate decoding performance when using label-shuffled data, and gray lines indicate theoretical chance level (0.25 for behavior discrimination, 0.5 for behavior identification). The data are presented as mean ± s.d. **G-H**, Confusion matrices from behavior discrimination decoding of the baseline (G) and parkinsonian (H) states. Rows represent actual behaviors and columns represent the predicted labels by the decoder. Values indicate the decoder’s prediction ratios for each actual behavior. For, forward; Ipsi, ipsilateral turn; Con, contralateral turn; KL divergence, Kullback-Leibler divergence; ns, nonsignificant; *P < 0.05.

To control for differences in recorded neuron numbers across sessions and cell types, we generated pseudopopulations with fixed neuron numbers based on the mean population size per session (ChAT: 9, PV: 6, D1: 112, A2a: 155). Neurons and behavioral events were randomly sampled from pooled session data, allowing matched population sizes between baseline and parkinsonian states. Decoding performance was quantified as balanced mean accuracy averaged across 100 repetitions (see Methods).

Behavior discrimination was significantly above chance level in all four cell types in the baseline states (P < 0.001; Figure 3B). Following dopamine depletion, discrimination accuracy significantly decreased across all populations (ChAT, PV, D1: P < 0.001; A2a: P = 0.0011). Notably, ChAT interneuron decoding fell to chance level (P = 0.18), whereas PV interneurons and both SPN populations retained above-chance performance (P < 0.001). Similarly, behavior identification by ChAT interneurons significantly declined across all four behaviors (forward locomotion, stop, and ipsilateral turn: P < 0.001; contralateral turn: p = 0.027; Figure 3C–F). Stop identification was particularly impaired, falling to chance level (P = 1), highlighting a prominent deficit in stop-related encoding.

To determine whether impaired discrimination reflected a loss of behavioral information rather than biased classification, we quantified the Kullback–Leibler (KL) divergence of confusion matrices from the theoretical chance distribution (Figure 3G, H). Although KL divergence was significant across all cell types in the baseline states, it remained significant in PV interneurons and both SPN populations (P < 0.001) but not in ChAT interneurons (P = 1) following dopamine depletion. These findings were consistent when analyses were restricted to longitudinally tracked neurons (Supplementary Figure 5). Moreover, increasing pseudopopulation size failed to restore ChAT decoding performance, and analyses using actual population data similarly revealed near-chance discrimination accuracy (Supplementary Figure 6), indicating that the impairment was not attributable to pseudopopulation sampling.

### Selective loss of directional tuning in PV interneurons during the parkinsonian state

Although all four cell types encoded behavioral states, their directional tuning during turning behaviors remained unclear. We therefore quantified directional selectivity using a bias index derived from each neuron’s ipsilateral- and contralateral-turn activity (Figure 4A, B). In the baseline state, ChAT interneurons showed no significant directional preference (P = 0.55), whereas PV interneurons and both SPN populations exhibited a significant contralateral-turn bias (PV: P = 0.029; D1: P = 4.7 × 10⁻¹³; A2a: P = 0.029; Figure 4C). Following dopamine depletion, PV interneurons lost this significant contralateral preference (p = 0.080), whereas D1- and A2a-SPNs retained it (P = 0.0011 and P = 3.4 × 10⁻⁵, respectively). ChAT interneurons continued to show no significant directional preference (P = 0.080; Figure 4D).

**Figure 4.**
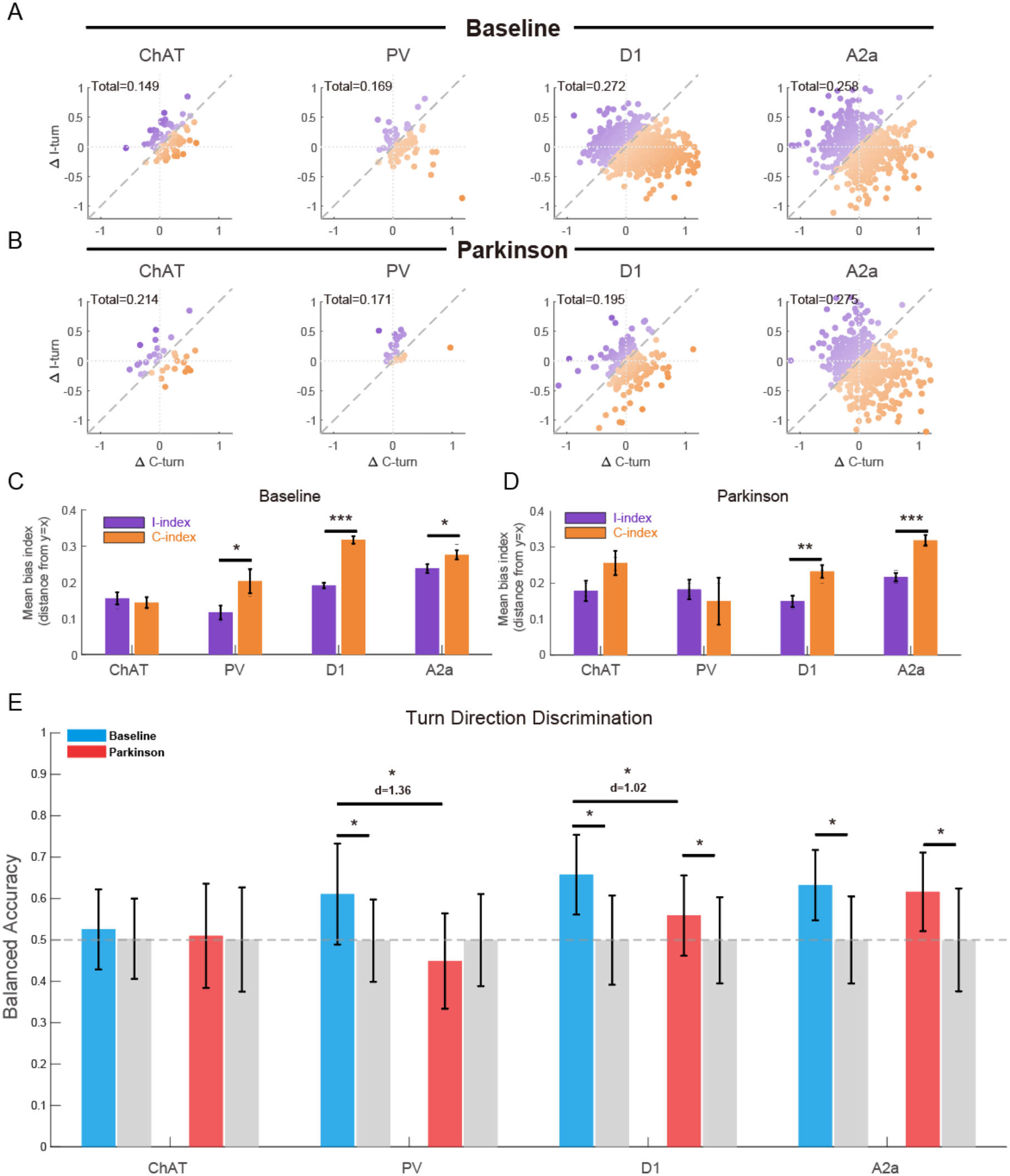
Degradation of directional specificity and ensemble tuning during turning behaviors. **A**, Scatter plots showing turn-related calcium activity changes for individual ChAT, PV interneurons and D1- and A2a-SPNs under baseline state. For each neuron, the activity change associated with contralateral turn (ΔC-turn: post onset - pre onset) is plotted against that associated with ipsilateral turn (ΔI-turn: post onset - pre onset). Each point represents one neuron, and the dashed diagonal indicates equal responses to ipsilateral and contralateral turn. Purple and orange points indicate neurons preferentially associated with ipsilateral and contralateral turn, respectively. **B**, Corresponding distributions of turn-related activity changes under the parkinsonian state. **C-D**, Mean ipsilateral-turn index (I-index) and contralateral-turn index (C-index) for each neuronal population under baseline (C) and parkinsonian (D) states. **E**, Decoding accuracy for discriminating ipsilateral from contralateral turn using population calcium activity. Blue bars indicate decoding performance under baseline state, red bars indicate performance under parkinsonian state. Gray bars indicate decoding performance when using label-shuffled data for training, and gray dashed lines denote theoretical chance level (0.5). The data are presented as mean ± s.d.

To further assess population-level directional encoding, we used decoding analysis to distinguish ipsilateral from contralateral turns (Figure 4E). In the baseline states, decoding accuracy was significantly above chance in PV interneurons and both SPN populations (P < 0.001 for all), but not in ChAT interneurons (P = 0.13). Following dopamine depletion, decoding accuracy significantly decreased in PV interneurons and D1-SPNs (P < 0.001 for both). Notably, PV decoding fell to chance level (P = 1), whereas D1-SPNs retained above-chance performance (P < 0.001). A2a-SPNs also maintained above-chance decoding without a significant change from baseline (P = 1). ChAT decoding remained unchanged between states (P = 1). Together, these findings reveal cell type-specific alterations in directional encoding following dopamine depletion, with PV interneurons showing the most pronounced impairment in contralateral-turn representation.

### Stop-locked closed-loop inhibition of ChAT interneurons reduces immobility in parkinsonian mice

To determine whether stop-related ChAT interneuron hyperactivity contributes to parkinsonian hypokinesia, we developed a closed-loop optogenetic inhibition (CLOI) system that detected stop onset in real time and triggered eNpHR3.0-mediated inhibition (Figure 5A–C, Supplementary Video 1). Freely moving mice explored an open-field arena for 12 min, divided into six 2-min minisessions with alternating laser-OFF (1, 3, 5) and laser-ON (2, 4, 6) periods, allowing within-session comparisons (Figure 5D, E). All experiments were performed in the parkinsonian state after unilateral 6-OHDA lesions of the MFB.

**Figure 5.**
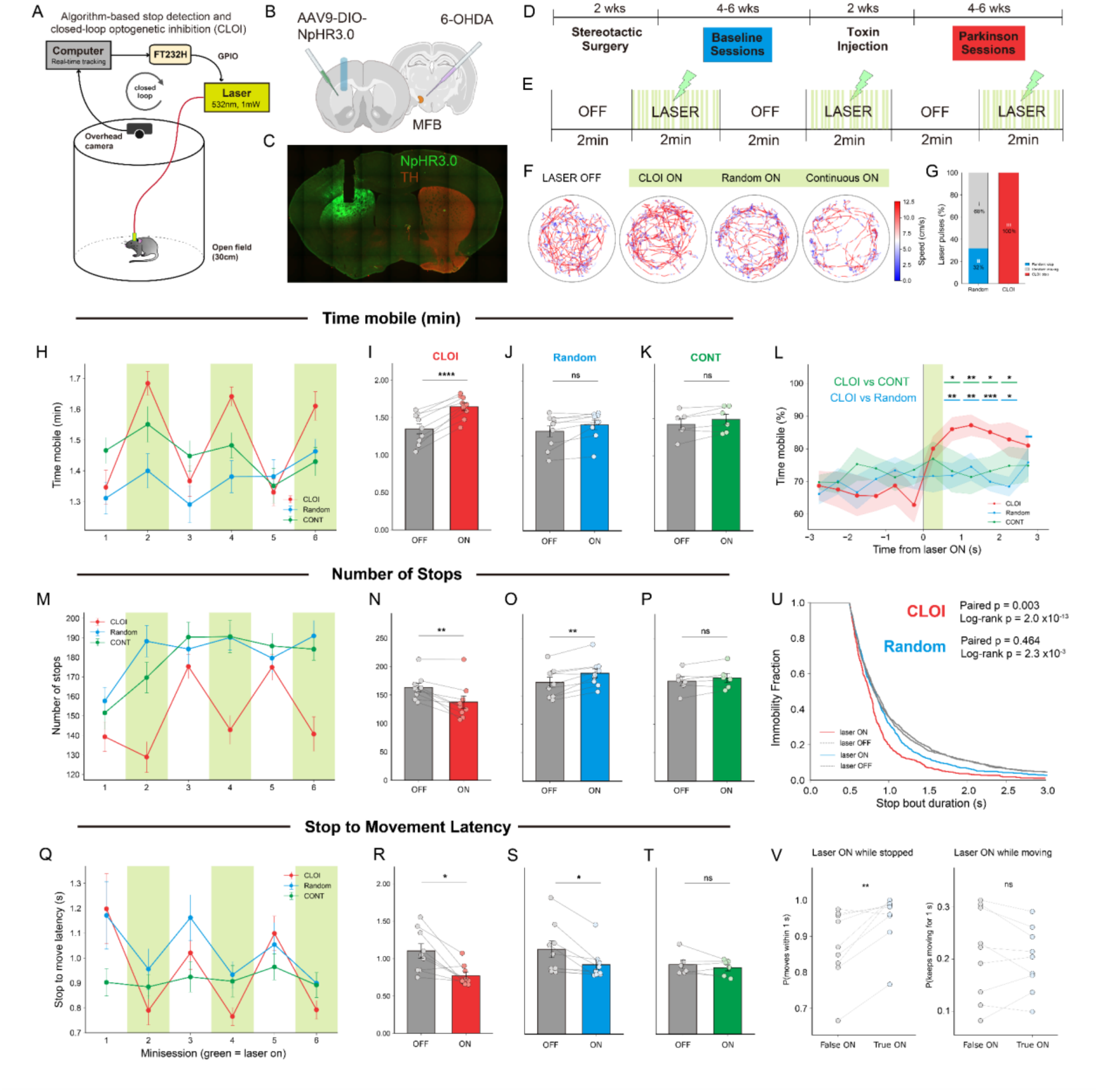
Closed-loop optogenetic inhibition of striatal ChAT interneurons at stop onset reduces immobility in parkinsonian mice. **A**, CLOI system. An overhead camera tracked the freely moving mouse in real time and a custom algorithm classified each frame as Move or Stop. On detecting a stop, the algorithm triggered a 532-nm laser (1.0 mW at the fiber tip) through an FT232H interface to inhibit NpHR3.0-expressing ChAT interneurons through the implanted optical fiber. **B**, Cre-dependent AAV9-DIO-NpHR3.0 was injected into the dorsal striatum of ChAT-Cre mice and an optical fiber was implanted above the injection site. The parkinsonian state was induced by unilateral 6-OHDA lesion of the medial forebrain bundle (MFB). **C**, Representative coronal section showing NpHR3.0 (green) in the striatum and tyrosine hydroxylase (orange) confirming the unilateral dopaminergic lesion. **D**, Experimental timeline. Stereotaxic surgery was followed by 2 wk of recovery, baseline sessions over 4–6 wk, 6-OHDA injection followed by 2 wk of recovery, and parkinsonian sessions over 4–6 wk. **E**, Within-session protocol of six 2-min minisessions alternating laser OFF (minisessions 1, 3, 5) and ON (minisessions 2, 4, 6). **F**, Representative movement trajectories of one parkinsonian mouse, color-coded by instantaneous running speed (blue, slow; white, the path-length-weighted median speed; red, fast; color bar in cm/s), for laser-OFF (CLOI OFF), CLOI-ON, random-ON and continuous-ON minisessions. **G**, Behavioral state at the onset of every laser pulse delivered in laser-ON minisessions, read from the real-time tracker and classified as stopped or moving (random, 27 sessions, 4,257 pulses; CLOI, 27 sessions, 4,242 pulses). i, random pulses delivered during movement; ii, random pulses delivered during a stop; iii, CLOI pulses delivered during a stop. paired t-test on per-mouse percentages (p < 0.0001, n = 9 mice). **H–T**, Whole-session analysis in the parkinsonian state. **H–K**, Time mobile. Per-minisession time course for CLOI (red), random (blue) and continuous (green) with green shading marking laser-ON minisessions (H), and laser-OFF versus laser-ON values (OFF = minisessions 1, 3, 5; ON = 2, 4, 6) for CLOI (I), random (J) and continuous (K), individual mice are connected. **L**, Percentage of time mobile in 0.5-s bins over a ±3 s window aligned to the laser OFF-to-ON minisession transition. Horizontal bars mark bins in which CLOI differs from random (blue) or from continuous (green) stimulation by exploratory bin-wise paired t-tests, uncorrected, p < 0.05. **M–P**, Number of stops. Time course (M) and OFF-vs-ON contrasts for CLOI (N), random (O) and continuous (P). **Q–T**, Stop-to-move latency. Time course (Q) and OFF-vs-ON contrasts for CLOI (R), random (S) and continuous (T). **U**, Kaplan–Meier survival of parkinsonian immobility bouts of at least 0.5 s during laser-ON minisessions (CLOI, red; random, blue) and during the paired laser-OFF minisessions of each session type (gray dashed). CLOI, 537 laser-ON and 1,212 laser-OFF bouts; random, 1,008 and 1,235. The two laser-OFF curves did not differ (log-rank p = 0.90). **V**, Random sessions, per mouse. Pulses were classified as stopped or moving at pulse onset by the same rule as in G. For pulses delivered while the animal was stopped, the probability that movement resumed within 1 s (left); for pulses delivered while it was moving, the probability that it continued to move for 1 s (right). True ON denotes real laser pulses and false ON the imaginary laser, defined as the same pulse train copied into the preceding laser-OFF minisession after a random time shift and averaged over 200 trains per session. Circles connected by lines are individual mice. Time courses in H, M and Q show mean ± s.e.m. across sessions (CLOI 27, random 27, continuous 18). All other panels show mean ± s.e.m. across mice and all tests were performed on per-mouse values. Laser-OFF versus laser-ON comparisons in I–K, N–P and R–T used two-sided paired t-tests with Benjamini–Hochberg FDR correction across the three protocols within each measure. n = 9 mice for CLOI and random, n = 6 for continuous. *P < 0.05, **P < 0.01, ***P < 0.001, ****P < 0.0001.

To assess the temporal specificity of inhibition, we compared stop-locked CLOI with random inhibition (behavior-independent pulses matched in number) and continuous inhibition throughout laser-ON minisessions. CLOI used a pulsed inhibition protocol established for eNpHR3.0-mediated silencing of striatal interneurons.^14^ Representative trajectories showed increased exploration during CLOI-ON compared with laser-OFF, random-ON, and continuous-ON periods (Figure 5F, Supplementary Figure 7). Consistent with the intended targeting, every CLOI pulse began while the animal was stopped (100% of pulse onsets), compared with 32.0 ± 3.1% under random inhibition (mean ± s.e.m., n = 9 mice; paired t-test, P = 2 × 10⁻⁸; Figure 5G).

CLOI increased time spent mobile during laser-ON versus laser-OFF minisessions (1.35 to 1.65 min; P = 7 × 10⁻⁵), whereas random and continuous inhibition produced no significant changes (P = 0.052 and 0.062, respectively; Figure 5H–K). This increase emerged within 1 s of laser onset and persisted for approximately 2.5 s relative to the other inhibition conditions (exploratory bin-wise paired t-tests, uncorrected P < 0.05; Figure 5L).

CLOI also reduced the number of stop bouts (163 to 137; P = 0.0049; Figure 5M, N), whereas random inhibition increased stop frequency (174 to 190; P = 0.0049; Figure 5O) and continuous inhibition had no significant effect (P = 0.13; Figure 5P). Notably, the increase under random inhibition was driven by the first OFF-to-ON transition and was not sustained across subsequent minisessions (P = 0.26), whereas the CLOI effect remained consistent throughout the session (P = 0.0047; Supplementary Figure 9).

We next examined stop-to-move latency. CLOI significantly shortened this latency (1.10 to 0.77 s; P = 0.018; Figure 5Q, R), as did random inhibition (1.13 to 0.93 s; P = 0.018; Figure 5S), whereas continuous inhibition had no effect (0.93 to 0.89 s; P = 0.37; Figure 5T). However, the effect of random inhibition was not sustained across later minisessions (P = 0.059), unlike CLOI (P = 0.0035; Supplementary Figure 9).

At the individual stop-bout level, Kaplan–Meier analysis revealed faster movement initiation during CLOI-ON than paired laser-OFF minisessions (log-rank test, P = 2.0 × 10⁻¹³). The per-mouse median stop-bout duration decreased from 0.81 to 0.71 s (paired t-test, P = 0.003). Random inhibition did not alter the per-mouse median duration (0.80 vs. 0.79 s; P = 0.46), although the overall survival curves differed significantly (log-rank test, P = 2.3 × 10⁻³; Figure 5U).

Finally, to determine whether inhibition had distinct effects depending on behavioral state, we used the random sessions in which pulses were delivered during both stops and movement, and compared real laser pulses with temporally shifted pulses applied to the preceding laser-OFF minisession (imaginary laser). During immobility, real pulses increased the probability of movement resumption within 1 s (0.87 to 0.95; paired t-test, P = 0.005, n = 9). In contrast, pulses delivered during movement did not affect the probability of continued movement (0.21 vs. 0.20; P = 0.41; Figure 5V).

## DISCUSSION

### Selective degradation of behavioral representations in ChAT interneurons

In the present study, dopamine depletion differentially disrupts behavioral-state encoding across striatal cell types. Although decoding accuracy declined in all populations, only ChAT interneuron activity failed to distinguish behaviors above chance. This selective loss suggests that ChAT interneurons are particularly vulnerable to dopamine-dependent circuit dysfunction. Evidence suggests that dopamine depletion appears to remodel ChAT function while relatively sparing structural integrity.^9,10^ Several physiological and circuit properties may contribute to this selective vulnerability. First, ChAT interneuron pacemaking depends on HCN and SK conductances, both of which are reduced by dopamine depletion.^9,15,16^ Dopamine depletion reduces both HCN- and SK-mediated currents, slowing autonomous firing and altering the temporal structure of cholinergic activity; chronic L-DOPA treatment further modifies these intrinsic properties.^9,17^ Second, ChAT interneurons also occupy a distinctive position in striatal circuits.^18^ Each ChAT interneuron possesses an extensive axonal arborization capable of influencing neighboring neurons, allowing a remarkably small neuronal population to coordinate activity across large regions of the striatum.^19,20^ ChAT activity synchronizes MSN networks at movement-bout termination and during spontaneous behavioral-state transitions.^6,7^ Disrupted ChAT firing could therefore impair ensemble organization. Finally, ChAT interneurons integrate inputs from associative cortex, intralaminar thalamus, globus pallidus externa, pedunculopontine nucleus, and residual dopaminergic terminals, whereas PV interneurons primarily receive sensorimotor cortical input.^21^ Dopamine depletion may therefore affect cholinergic activity through both altered intrinsic excitability and disruption of the distributed synaptic signals that regulate ChAT interneurons.

### Loss of behavioral-state transition encoding as a selective computational deficit

Dopamine depletion may compromise the internal signals that mark movement termination and facilitate the subsequent transition back into movement. Consistent with this interpretation, in vivo voltage imaging has shown that ChAT membrane-potential oscillations are phase-locked to locomotor rhythms, supporting a role in organizing the temporal structure of behavior.^22^ This interpretation also aligns with population-level models of basal ganglia function, in which coordinated activity across multiple neuronal populations regulates transitions between competing action states.^5,23^ Together with preserved SPN directional tuning, our findings suggest that dopamine depletion preferentially impairs temporal organization of actions while relatively sparing directional information. This distinction may be relevant to bradykinesia and freezing of gait, which involve impaired movement initiation and switching. Cholinergic-system degeneration has also been associated with falls and freezing of gait in human PET studies.^24,25^ Thus, loss of stop-related ChAT representations may contribute to prolonged stopping, delayed movement initiation, and impaired transitions between motor states.

### Differential disruption of movement-direction representations across striatal populations

Whereas ChAT interneurons showed impaired behavioral-state encoding, PV interneurons showed reduced directional tuning and ipsilateral-versus-contralateral turn decoding after dopamine depletion. D1- and A2a-SPNs largely retained directional representations. This dissociation suggests that SPNs preserve movement-direction information, while PV interneurons may help refine its expression across local striatal networks.

This interpretation is consistent with the established role of PV interneurons as fast-spiking feedforward inhibitory neurons that regulate the temporal precision of corticostriatal information processing.^26,27^ Through perisomatic inhibition of neighboring projection neurons, PV interneurons can suppress competing activity and sharpen the selection of action-specific neuronal ensembles. Dopamine loss has been shown to reduce PV interneuron excitability through D1/D5 receptor-dependent mechanisms and to weaken their functional interactions with projection neurons.^11,28^ Our findings extend these observations by demonstrating that this physiological remodeling is accompanied by a population-level degradation of directional tuning, suggesting a specific computational consequence of altered PV function.

Preserved directional decoding in D1- and A2a-SPNs despite impaired PV tuning suggests that direction coding and movement precision rely partly on distinct circuit mechanisms. Although projection neurons may continue to encode the directional component of an action, diminished PV-mediated inhibition could reduce the contrast, reliability, or temporal specificity of these representations within local microcircuits. Loss of PV directional tuning may therefore impair the fidelity of lateralized motor coding without abolishing directional information itself. More broadly, these findings may suggest that dopamine depletion disrupts not only whether actions are represented, but also how precisely competing action representations are refined, providing a potential circuit mechanism for the impaired precision of movement in the parkinsonian state.

### Behavior-state-dependent cholinergic modulation as a therapeutic strategy

Our closed-loop optogenetic experiments indicate that the effect of inhibiting striatal ChAT interneurons in the parkinsonian state depends on the timing of inhibition relative to behavior, rather than continuous or random suppression of cholinergic activity. Inhibition delivered at stop onset reduced immobility and increased the time spent moving, whereas neither the same number of pulses delivered at behavior-independent times nor continuous illumination increased the time spent moving.

Stop-locked inhibition shortened the latency from stopping to the next movement. This is consistent with the view that the physiological decline of cholinergic activity at stop onset permits the next behavioral transition, and that transiently relieving the pathological stop-phase cholinergic signal facilitates re-entry into movement. The effect was observed within the first second of the laser-ON minisession and at the level of single immobility bouts.

Random inhibition also shortened the stop-to-move latency. Under random inhibition 32.0% of pulses were delivered during a stop, compared with 100% under CLOI. This suggests that partial effects in random inhibition can represent a diluted form of stop-locked inhibition.

The number of stops significantly decreased under CLOI and increased under random inhibition, the latter driven by the first OFF-to-ON minisession pair. The reduction under CLOI, together with the shortened stop-to-move latency, accounts for the increase in time mobile, in that fewer stops occurred and those that did occur were shorter. Under random inhibition the shortened latency was offset by the increase in the number of stops, which is consistent with the absence of a net change in time mobile.

Continuous inhibition throughout the 2-min ON minisession did not significantly change any measures. Although it is well known that sustained inhibition of cholinergic activity through pharmacological intervention can alleviate parkinsonian motor deficits,^29^ those manipulations are not behavior-state dependent. Under prolonged 532-nm illumination halorhodopsin accumulates in an inactive state, so that the hyperpolarization it produces decays (time constant ∼17 s) during continuous illumination and recovers only incompletely in darkness unless a blue-light pulse is applied.^30^ Prolonged chloride pumping also shifts the GABAA reversal potential and can leave neurons transiently more excitable after light offset.^31,32^ For this reason in vivo protocols using eNpHR3.0 deliver light as repeated short pulses separated by intervals that allow recovery, rather than continuously.^14^ Continuous laser ON in the present experiment therefore most likely produced effective inhibition only during the first seconds of each ON minisession, whereas the repeated 0.5 s pulses used in CLOI and random inhibition were likely within the window of effective repetitive inhibition.

Nonetheless, continuous inhibition provides a control for the amount of light delivered to the striatum. The pulsed protocols illuminated the striatum for approximately 22% of each ON minisession, whereas continuous illumination did so throughout. The behavioral changes observed under CLOI therefore did not follow from the quantity of light reaching the tissue. More broadly, this argues that modulation of the striatal cholinergic system may be most effective when it is delivered contingent on specific behavioral epochs rather than tonically.

These findings suggest that aberrant cholinergic activity primarily disrupts the neural computations governing behavioral-state transitions rather than movement execution per se. Such state-dependent dysfunction offers a mechanistic account of characteristic parkinsonian symptoms such as freezing of gait, which is increasingly understood as a failure to switch between motor states rather than a loss of motor commands.^24,25^

In the development of deep brain stimulation, the current paradigm is moving toward closed-loop delivery, which offers significant benefits. Recently, adaptive stimulation titrated to subthalamic beta power improves symptom control over continuous stimulation^33,34^ and received regulatory approval in 2025 on the basis of a randomized crossover trial.^35^ Our results point to another angle in adaptive system in which the behavioral state itself serves as the trigger. Emerging high-bandwidth implantable brain–computer interfaces and wearable sensors can decode ongoing behavioral states in real time and could feed that information forward so that neuromodulation is applied in the epochs in which the pathological signal is expressed. In this perspective, behavior state dependent cholinergic modulation may provide a proof of concept for adaptive, behavior-contingent neuromodulation strategies in Parkinson’s disease.

### Limitation

Several limitations should be considered when interpreting these findings. First, the relatively small numbers of recorded ChAT and PV interneurons compared to SPNs limited the statistical power. Second, pseudopopulation decoding excluded trial-by-trial noise correlations and therefore did not capture the full structure of ensemble activity.^36,37^ Analyses of simultaneously recorded ChAT ensembles yielded similar results (Supplementary Figure 6B), but simultaneous recording of larger population are needed to assess changes in coordinated population dynamics. Third, Closed loop inhibition experiment lacked opsin-negative controls and did not directly verify neuronal inhibition. The real-time classifier distinguished only movement from immobility and triggered inhibition approximately 0.1 s after movement cessation; finer characterization of the evoked behaviors requires offline pose tracking.

## Conclusion

Overall, our findings show that dopamine depletion selectively degrades behavioral representations across striatal cell types, with preferential impairment of behavior-state encoding in ChAT interneurons and directional fidelity in PV interneurons. These findings reframe parkinsonian striatal dysfunction as a disruption of cell-type-specific neural computations and identify behavior-state-dependent inhibition of striatal cholinergic interneurons as a potential strategy for alleviating parkinsonian motor symptoms.

## METHODS

### Animals

All experimental protocols were reviewed and approved by the Institutional Animal Care and Use Committee of Seoul National University and performed in compliance with the institutional guidelines for the care and use of laboratory animals from the Seoul National University (SNU-230704-2-6). The mice were housed under a 12/12-h light/dark cycle (lights on from 08:00 to 20:00) and provided with standard chow and water ad libitum, unless otherwise noted. A total of 8 dopamine receptor D1 (D1)-Cre mice (B6.FVB(Cg)-Tg(Drd1-cre)EY262Gsat/Mmucd, MMRRC, stock no. 030989-UCD, RRID:MMRRC_030989-UCD), 5 adenosine A2a receptor (A2a)-Cre mice (B6.FVB(Cg)-Tg(Adora2a-cre)KG139Gsat/Mmucd, MMRRC, stock no. 036158-UCD, RRID:MMRRC_036158-UCD), 9 choline acetyltransferase (ChAT)-Cre mice (B6;129S6-ChATtm2(cre)Lowl/J, ChAT-IRES-Cre, Jackson Laboratory, stock no. 006410), and 10 parvalbumin (PV)-Cre mice (B6.129P2-Pvalbtm1(cre)Arbr/J, Pvalb-IRES-Cre, Jackson Laboratory, stock no. 017320) were used in this study. Animals of both sexes were used without distinction.

### Stereotaxic virus injection and lens implantation

Adult mice (≥10 weeks old) were anesthetized by intraperitoneal injection of ketamine (120 mg/kg) and xylazine (20 mg/kg) in saline and placed in a stereotaxic apparatus (Kopf Instruments; USA). A small craniotomy was first made over the right dorsal striatum using a dental drill under stereotaxic guidance. AAV1-hSyn-FLEX-jGCaMP8f-WPRE (Addgene #162379) was unilaterally injected into the right dorsal striatum. Viral particles were produced at a concentration of ≥5×10¹² vg/mL and stored at −80°C until use. A total volume of 210 nL was infused using a glass micropipette connected to a micromanipulator (WPI Nanoliter), delivered as three sequential injections of 70 nL each. The virus injections were performed at the following coordinates relative to bregma: first injection, AP +0.2 mm, ML +2.0 mm, DV −2.3 mm; second injection, AP +0.7 mm, ML +1.8 mm, DV −2.3 mm; third injection, AP +0.7 mm, ML +2.2 mm, DV −2.3 mm. Each 70 nL injection was infused over 5 min, and the glass pipette was kept at the target site for 5 min before proceeding to the next injection. After the final infusion, the pipette was slowly withdrawn. Subsequently, a GRIN lens with a 1 mm diameter (Inscopix) was implanted into the right dorsal striatum at the following coordinates relative to bregma: AP +0.45 mm, ML +2.0 mm, DV −2.3 mm. The lens was lowered incrementally in 0.1 mm steps, with a 2-min dwell time at each step, until reaching the final target depth.

### Optical fiber insertion

For closed-loop optogenetic inhibition experiments, ChAT-Cre mice received a unilateral injection of AAV9-DIO-NpHR3.0 into the right dorsal striatum, using the stereotaxic and pressure-injection procedures described above. Immediately after the final infusion, an optical fiber was implanted with its tip positioned directly above the injection site and secured to the skull with dental cement. Mice were allowed 2-3 weeks for recovery and opsin expression before behavioral testing. NpHR3.0 expression in the dorsal striatum and fiber placement were verified post hoc in coronal sections immunostained for tyrosine hydroxylase (Figure 5C; see Histological confirmation of dopaminergic lesion).

### 6-OHDA injection

Following baseline behavioral testing, mice were unilaterally injected with the neurotoxin 6-hydroxydopamine (6-OHDA; Sigma-Aldrich) into the right medial forebrain bundle (MFB). To reduce 6-OHDA–induced noradrenergic and serotonergic depletion, mice were pretreated with desipramine (25 mg/kg, dissolved in 0.9% saline) via intraperitoneal injection 30 min prior to 6-OHDA administration. 6-OHDA was freshly dissolved in 0.9% saline containing 0.2% ascorbic acid (pH 7.4) at a concentration of 10 μg/μl and injected at the following coordinates relative to bregma: AP +1.2 mm, ML +1.1 mm, DV −5.0 mm. After surgery, mice were weighed daily and received subcutaneous injections of dextrose. Supportive care was continued for 2 weeks after surgery.

### Behavioral confirmation of dopaminergic lesion

To verify the extent of the dopaminergic lesion, mice were subjected to an apomorphine-induced rotation test one week after 6-OHDA injection. Mice received a subcutaneous injection of apomorphine (0.1 mg/kg USP) to perform an apomorphine-induced rotation test. Contralateral rotations relative to the lesioned side were recorded for 10 min. Mice displaying robust contralateral turning behavior were considered to have successful unilateral dopaminergic lesions.

### Histological confirmation of dopaminergic lesion

To confirm the unilateral lesion, TH-stained sections through the dorsal striatum were imaged on an Axio Scan 7 (Zeiss), and the raw 16-bit AF594 (TH) channel was quantified in MATLAB. In each section, regions of interest were placed in the dorsal striatum of both hemispheres, and background-subtracted mean TH intensity was measured. Depletion was expressed, per animal (averaged across sections), as the residual TH ratio (lesioned/intact).

### Behavioral tests

Following recovery from surgery and a minimum of 2 weeks to allow for viral expression, mice were placed in a circular arena (30 cm diameter) for an open-field test (OFT), concurrently with in vivo 1-photon calcium imaging using the nVoke system (Inscopix). Animals were allowed to freely explore the arena, and calcium signals were recorded for 10 min during each session.

Baseline behavior and calcium activity were recorded across three separate sessions. Mice that exhibited consistent baseline performance were then subjected to unilateral injection of 6-OHDA into the right MFB to induce a parkinsonian state. Following recovery from 6-OHDA–induced lesion, mice underwent three additional sessions of behavioral testing and in vivo calcium imaging. To minimize cable entanglement during calcium imaging, a commutator (Inscopix) attached to the ceiling was positioned between the miniscope and the acquisition system box. To synchronize behavioral videos with calcium imaging data, an Arduino-controlled LED was used to present visual cues during recording. The LED signal was captured both in the behavioral videos and by the Inscopix system, allowing corresponding frames from each recording to be aligned.

### Behavioral analysis

Behavior was recorded simultaneously using five cameras: a high-definition top-view camera (30 Hz; Logitech V-U0028) positioned 75 cm above the arena, and four USB 3.1 Blackfly cameras (BFS-U3-04S2C-CS; Teledyne FLIR) positioned diagonally around the arena to capture lateral views (Figure 1B). We developed automated behavioral-classification pipelines based on DeepLabCut (DLC)-derived skeletal keypoints, including the head, cervical spine, body center, proximal tail, and four limbs. Raw DLC coordinates were temporally smoothed using a Kalman filter to reduce high-frequency tracking noise and frame-to-frame jitter. Forward locomotion, stop, and turning (ipsilateral and contralateral to the lens implanted site) were quantified from the top-view recordings. Locomotion bouts were identified using a dual-threshold approach applied to z-scored body-center velocity. Candidate movement epochs were defined as contiguous periods in which velocity exceeded the mean by 0.5 standard deviations, allowing interruptions of up to three frames. An epoch was classified as locomotion only if it contained at least one time point exceeding the higher threshold of mean + 1 standard deviation. Forward locomotion was subsequently identified from these locomotor bouts based on the top-view movement trajectory. Immobility was defined as periods during which both z-scored nose and body-center velocities were below −0.5. Turning events were detected from the angular velocity of body orientation, defined by the nose-to-body-center vector. The orientation signal was unwrapped, temporally smoothed using a Kalman filter, and used to identify candidate turn epochs when the absolute angular velocity exceeded mean + 0.8 standard deviations, allowing gaps of up to three frames. An epoch was classified as a turn only if it contained at least one time point exceeding mean + 2 standard deviations. Turn angle was calculated as the difference between unwrapped body-orientation angles at the onset and offset of each epoch, and turn direction was determined by the sign of this angle.

Rearing and grooming were classified from the four diagonal-view recordings, which provided lateral postural information not available from the top view. For each frame, the camera providing the clearest lateral profile was dynamically selected using a lateral keypoint-spread metric, calculated as the perpendicular distance of major keypoints from the neck-to-tail axis, with a 0.15 hysteresis margin to prevent rapid switching between views. Rearing was identified from an upright, elongated posture using body-axis verticality, multi-camera support for a rearing-like posture, and body-axis straightness. Grooming was identified from a combination of compact body posture, posture angle, and nose/head movement. These features were calculated in sliding windows, Kalman filter-normalized, and integrated into weighted behavioral scores. Classifier thresholds and minimum-duration criteria were determined using manually annotated representative baseline recordings with an 80:20 train–test split, prioritizing low false-positive detection. Frames not classified as locomotion, stop, turning, rearing, or grooming were retained as unclassified behavior.

### Calcium imaging data processing and neuron selection

For each mouse, we selected a single behavior session that acquired a relatively higher number of neurons and motor behavior events. Raw calcium imaging videos were processed using the Inscopix Data Processing Software package (IDPS, Inscopix). Candidate ROIs of neuronal activities were first automatically identified using CNMF-E algorithm for D1 and A2a, and PCA-ICA algorithm for PV and ChAT experiments. Calcium traces were then manually inspected to eliminate false-positive reports.

### Neuronal activity clustering around motor behaviors

For each neuron, calcium signals were z-score normalized and aligned to forward locomotion, stop, ipsilateral turn and contralateral turn onset. Event-related responses were calculated as the mean signal during 0–1 s after onset minus the mean during -1 to 0 s. These four values formed a response vector for k-means clustering, performed separately for each cell type after pooling baseline and parkinsonian neurons. Cluster number was selected by the maximum mean silhouette score across k = 2–6. Full clustering parameters and visualization procedures are provided in Supplementary Methods.

### Neural decoding analysis

Linear discriminant analysis was used for four-class discrimination among the four motor behaviors and for binary identification of each behavior against randomly sampled time points. Pseudopopulations were constructed with matched neuron counts across states. Events were divided into two non-overlapping pools for two-fold cross-validation; balanced accuracy was averaged over 100 iterations. Chance performance and between-state differences were assessed using label-shuffling, bootstrap and permutation procedures. Confusion matrices were compared with a uniform chance distribution using Kullback–Leibler divergence. Detailed sampling and resampling procedures, including sensitivity analyses, are provided in Supplementary Methods.

### Directionality analysis

Turn-direction selectivity was quantified for each neuron using a signed directionality index. Calcium activity traces aligned to ipsilateral (I-turn) and contralateral (C-turn) turn onset were divided into pre-onset (−1 to <0 s) and post-onset (0 to 1 s) windows. For each turn direction, the response change (ΔI or ΔC) was calculated as the mean post-onset activity minus the mean pre-onset activity, with missing values omitted. The signed directionality index was calculated as DI = (ΔI − ΔC)/√2, corresponding to the signed perpendicular distance from the line of equal responses in the ΔC–ΔI plane. Positive and negative DI values indicated stronger ipsilateral and contralateral responses, respectively, and the absolute value of DI represented bias magnitude. For each cell type and behavioral condition, ipsilateral-bias magnitude was summarized from positive DI values, and contralateral-bias magnitude from the absolute values of negative DI values. Overall bias magnitude was summarized as the mean absolute DI across neurons. The distributions of ipsilateral- and contralateral-bias magnitudes were compared using two-sided Wilcoxon rank-sum tests

### Closed-loop optogenetic inhibition (CLOI) behavioral experiment and analysis

Nine ChAT-Cre mice expressing NpHR3.0 in ChAT interneurons and implanted with an optical fiber (see above) were used. Sessions were also conducted before the lesion, but only sessions in the parkinsonian state, induced by unilateral 6-OHDA lesion of the MFB (see 6-OHDA injection), are reported here. Sessions were separated by 1-2 days. All nine mice received CLOI and random sessions; six of them additionally received continuous sessions.

Freely moving mice explored a 30-cm-diameter circular open field for 12 min while an overhead camera (Logitech C920, 30 frames per second nominal) tracked the animal in real time. The actual inter-frame interval varied and the effective frame rate was approximately 25 frames per second. A computer-vision routine segmented the animal from the arena floor and classified each frame as Move or Stop from the frame-to-frame displacement of the body centroid: the animal was scored as moving when centroid speed exceeded 0.1 × the arena radius per second, with a 0.1-s hysteresis window so that a Stop was declared only after the animal remained below threshold for at least 0.1 s (debouncing the label). On detecting a stop during an ON minisession, the system triggered a 532-nm laser (1.0 mW at the fiber tip) to inhibit ChAT interneurons as a 0.5-s pulse followed by a 1.0-s refractory period, re-firing for as long as the animal remained stopped. The pulsed delivery scheme was adapted from an in vivo protocol for eNpHR3.0-mediated inhibition of striatal interneurons, in which 532-nm illumination is delivered as repeated pulses of 0.5–5 s separated by intervals of 1–8 s rather than continuously, so that the pump can recover between pulses^14^. Within this range we used the shortest pulse, which kept inhibition temporally specific to genuine immobility and preserved closed-loop responsiveness rather than maximizing the total coverage of immobile time. Each session comprised a 10-s LED synchronization period followed by six 2-min minisessions alternating laser OFF (minisessions 1, 3, 5) and ON (2, 4, 6), providing a within-session control.

Three laser-delivery protocols were compared in separate sessions (three sessions each): CLOI (closed-loop: laser triggered the instant the mouse stopped), random (the same number and total duration of laser pulses as in the same animal’s preceding CLOI session, delivered at pre-generated random times), and continuous (laser on for the entire ON minisession). The random session was matched to the preceding CLOI session of the same animal, and the order of protocols within each cycle was fixed. Continuous sessions were interleaved into the same cycle in five mice and were run as a separate block of three sessions in one mouse. This yielded 72 analyzed sessions (CLOI 27, random 27, continuous 18).

For each minisession, outcomes included time mobile, stop count and mean duration of stop bouts lasting at least 0.5 s. Laser-on and laser-off periods were compared using per-mouse paired tests over the full session and over later minisession pairs. Additional analyses included Kaplan–Meier estimation of immobility bouts, mobility around laser transitions, and pulse-level movement outcomes compared with time-shifted imaginary pulse trains. Full definitions and statistical procedures are provided in Supplementary Methods.

### Statistical analysis

Analyses were performed using MATLAB R2022b and Python 3.13.14. Data are reported as mean ± s.e.m. unless otherwise stated; P < 0.05 was considered significant. Behavioral and neural measures were compared using paired tests, and cluster proportions using chi-squared tests. Decoding performance was evaluated by resampling and permutation tests with correction for multiple comparisons. Optogenetic outcomes were assessed using paired tests on per-mouse values, with Benjamini–Hochberg correction across protocols. Exact tests, effect-size calculations and sensitivity analyses are described in Supplementary Methods.

## Data availability

The raw data supporting the findings of the present study are available on request from the corresponding author.

## Author contributions

Hyun Kyung Chung: Investigation, Formal analysis, Writing – original draft, Writing – review & editing. Seung Min Baek: Formal analysis, Writing – original draft. Chanhee Jeong: Formal analysis, Writing – original draft. Horim Shin: Methodology, Formal analysis, Writing – review & editing. Jinkyu Lee: Methodology, Formal analysis, Writing – review & editing. Jun Seok Kim: Formal analysis, Writing – review & editing. Jun Ho Park: Investigation, Writing – review & editing. Yeonghye Kim: Visualization, Writing – review & editing. Hyung Jin Choi: Supervision, Writing – review & editing. Jung Hwan Shin: Conceptualization, Methodology, Formal analysis, Supervision, Project administration, Funding acquisition, Writing – original draft, review & editing.

## Acknowledgements

We thank the members of Professor Hyung Jin Choi’s laboratory for their valuable technical assistance and support during the experimental procedures.

