## Supplementary Materials for "Cell-type-specific reorganization of striatal neuronal ensemble dynamics in the Parkinsonian state"

### SUPPLEMENTARY FIGURES

#### Supplementary Figure 1.

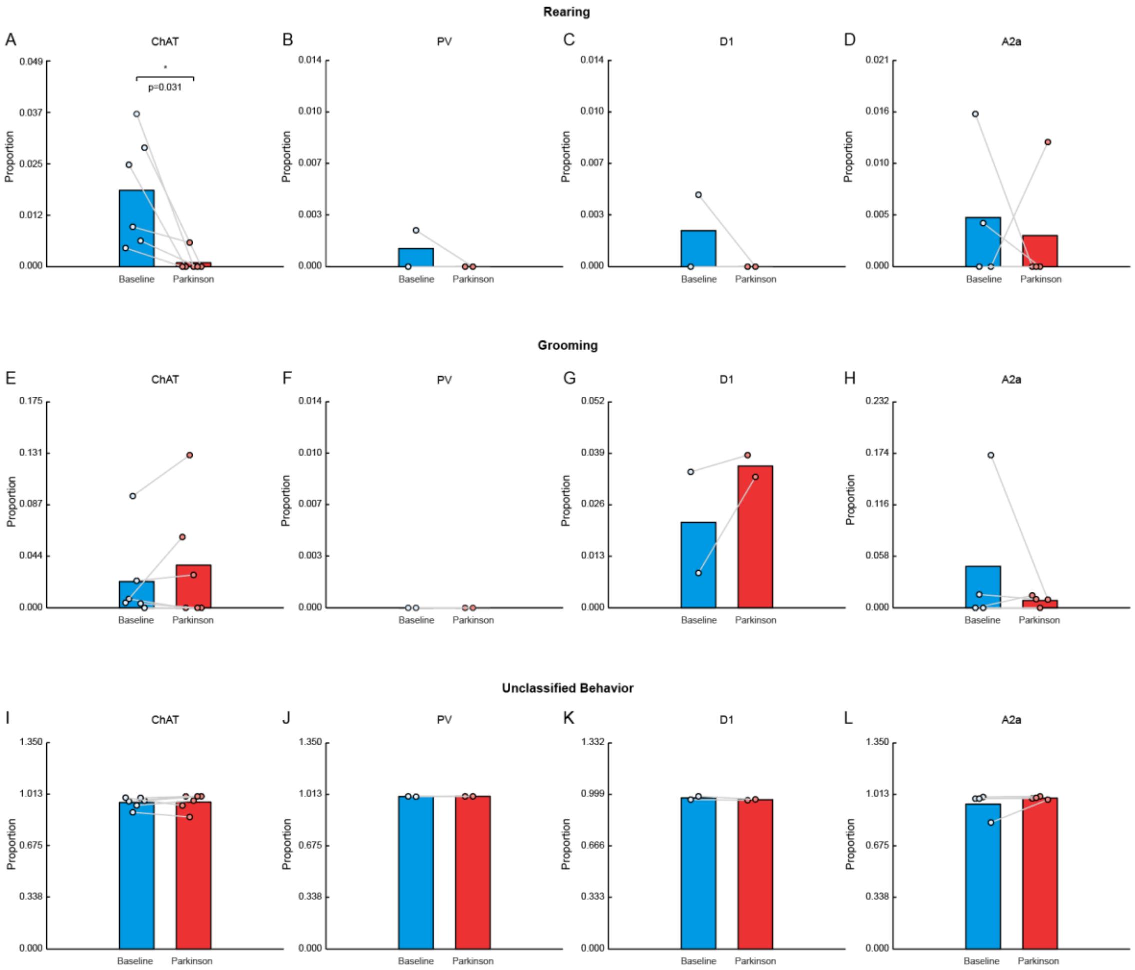



**Supplementary Figure 1.** Subclassification of residual other behavior into rearing, grooming, and unclassified behavior. After excluding major behavioral states classified from top-view tracking, residual frames were further subdivided into rearing, grooming, or unclassified behavior using prediction features derived from side-view DeepLabCut tracking. Bar graphs show the proportion of each predicted behavior within the original other-behavior period, compared between baseline and Parkinson conditions for ChAT, PV, D1, and A2a mice. Rearing is shown in panels **A-D**, grooming in panels **E-H**, and remaining unclassified behavior in panels **I-L**. Bars indicate group means, dots indicate individual mice, and gray lines connect paired baseline and parkinsonian sessions from the same mouse. Baseline and parkinsonian states are shown in blue and red, respectively. P values were calculated using paired t-tests; $*P < 0.05$.

#### Supplementary Figure 2.

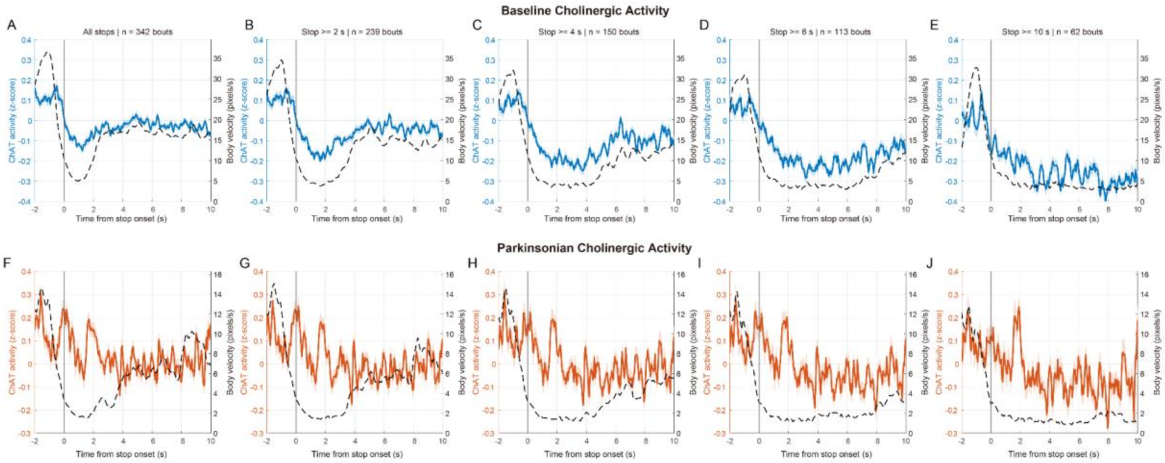



**Supplementary Figure 2.** ChAT activity remains elevated during prolonged stop bouts in the parkinsonian state. **A–E,** ChAT activity aligned to stop onset during baseline sessions for all identified stop bouts (A) and stop bouts lasting ≥2 s (B), ≥4 s (C), ≥6 s (D), or ≥10 s (E). **F–J**, Corresponding ChAT activity during the parkinsonian state. Blue and orange traces indicate mean of the normalized ChAT calcium activity during baseline and parkinsonian states, respectively, and shaded areas indicate s.e.m. Black dashed curves indicate body velocity, plotted on the right y axis. Vertical dashed lines indicate stop onset ($t = 0$). The number of stop bouts included in each analysis is indicated above each panel. ChAT activity remained suppressed throughout prolonged stop bouts under baseline state, whereas activity remained elevated after stop onset in the parkinsonian state, including during prolonged immobility.

#### Supplementary Figure 3.

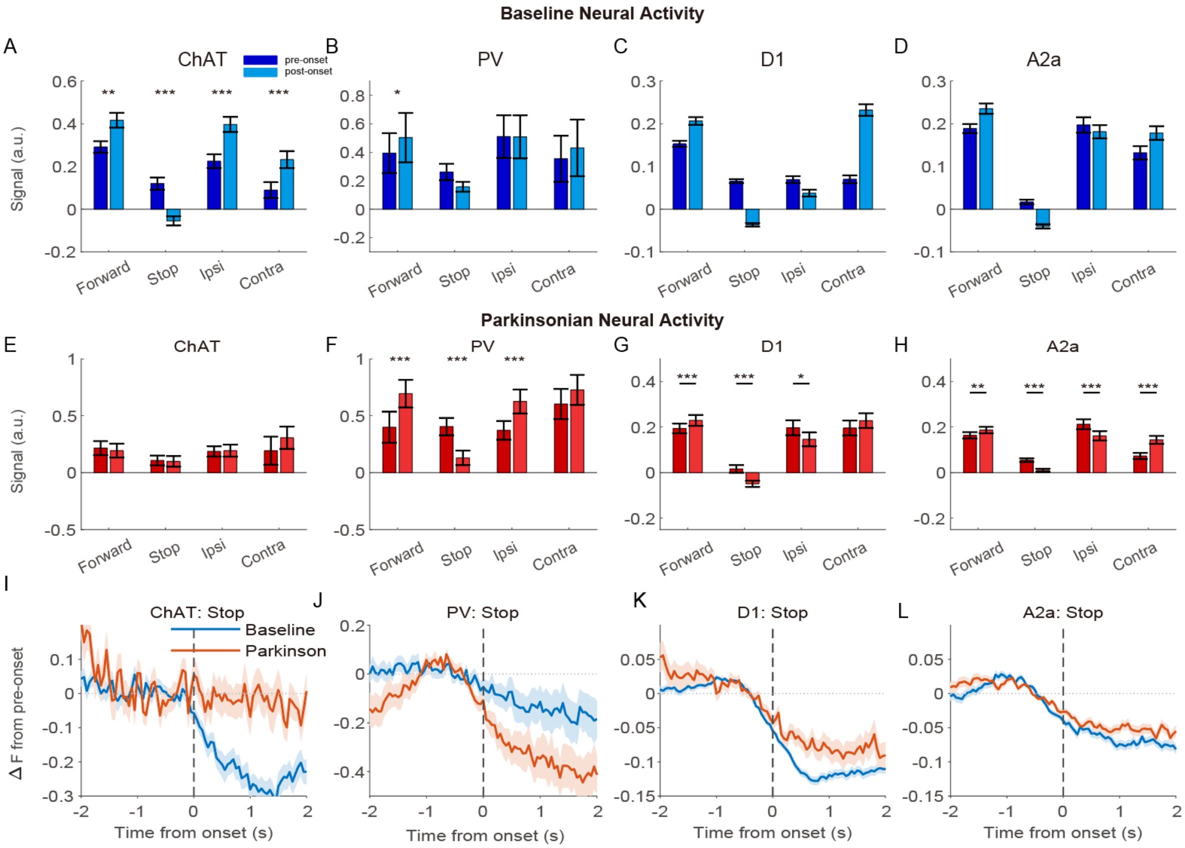

**Supplementary Figure 3.** Cell-type-specific neural activity patterns in longitudinally matched neurons across baseline and parkinsonian states. **A–D,** Baseline neural activity of longitudinally matched ChAT (A, n = 43), PV (B, n = 14), D1 (C, n = 35), and A2a (D, n = 106) neurons during forward locomotion, stop, ipsilateral turn, and contralateral turn. Bars show mean calcium activity during the pre-onset (−1 to 0 s) and post-onset (0 to 1 s) periods. **E–H**, Corresponding neural activity of the same longitudinally matched neurons in the parkinsonian state for ChAT (E), PV (F), D1 (G), and A2a (H). **I–L**, Stop-aligned calcium activity of longitudinally matched ChAT (I), PV (J), D1 (K), and A2a (L) neurons comparing baseline and parkinsonian states. Calcium signals in I–L are expressed as changes relative to pre-onset activity. Blue and orange indicate baseline and parkinsonian states, respectively, and shaded areas represent s.e.m. Vertical dashed lines indicate stop onset. Statistical comparisons were performed using paired analysis of the same neurons recorded in both baseline and parkinsonian states.

**Supplementary Figure 4.**

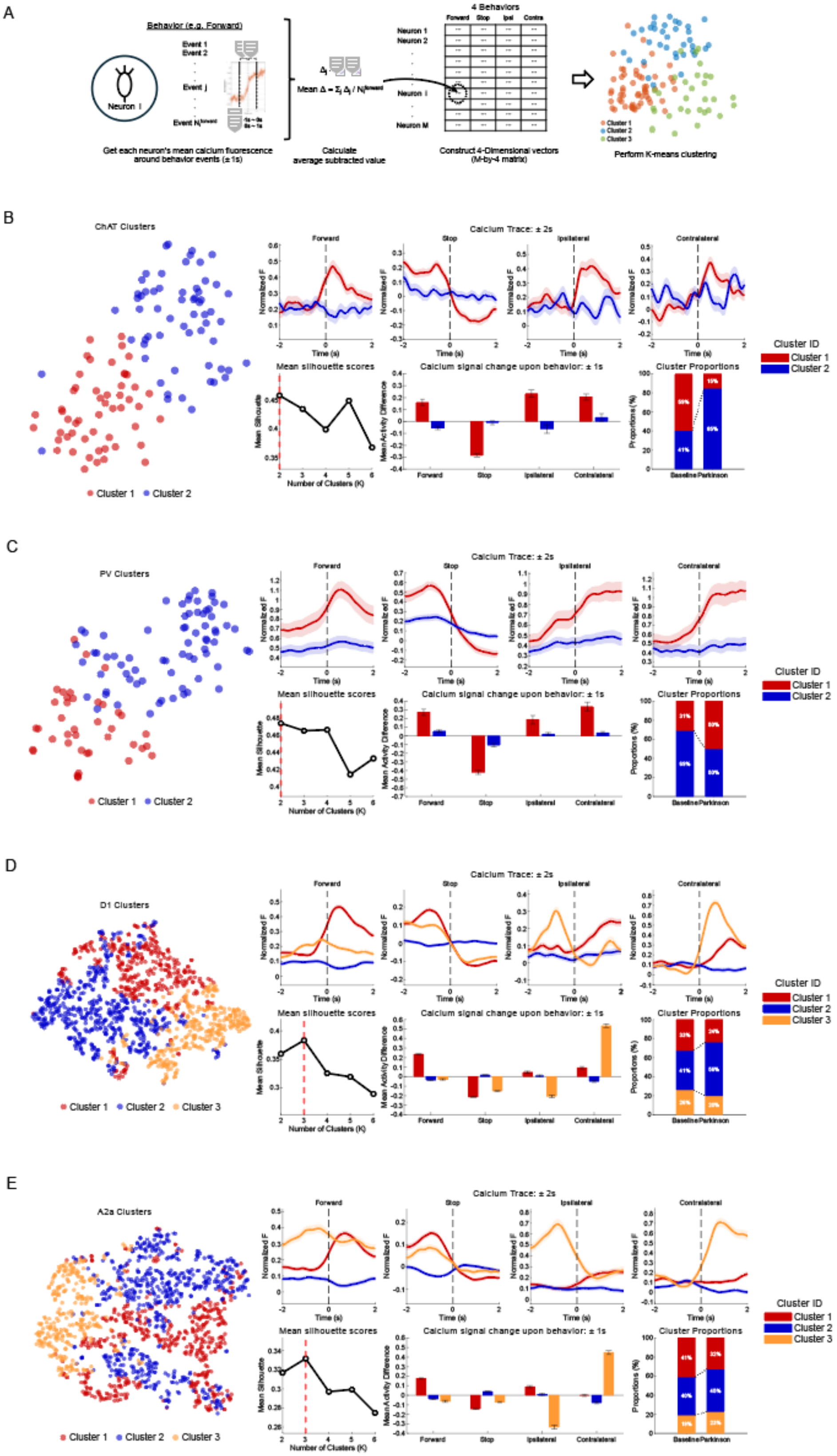

A
Behavior (e.g. Forward)
Neuron i
Event 1
Event 2
Event j
Event $N_i^{forward}$
-1s ~ 0s
0s ~ 1s
Get each neuron's mean calcium fluorescence around behavior events (± 1s)
$\Delta_j$
Mean $\Delta = \Sigma_j \Delta_j / N_i^{forward}$
Calculate average subtracted value
4 Behaviors
Forward Stop Ipsi Contra
Neuron 1
Neuron 2
Neuron i
Neuron M
Construct 4-Dimensional vectors (M-by-4 matrix)
Cluster 1
Cluster 2
Cluster 3
Perform K-means clustering

B
ChAT Clusters
Cluster 1 Cluster 2
Calcium Trace: ± 2s
Forward
Normalized F
0.6 0.5 0.4 0.3 0.2 0.1
-2 0 2
Time (s)
Stop
Normalized F
0.3 0.2 0.1 0 -0.1 -0.2 -0.3
-2 0 2
Time (s)
Ipsilateral
Normalized F
0.5 0.4 0.3 0.2 0.1 0
-2 0 2
Time (s)
Contralateral
Normalized F
0.5 0.4 0.3 0.2 0.1 0 -0.1 -0.2
-2 0 2
Time (s)
Mean silhouette scores
Mean Silhouette
0.45 0.4 0.35
2 3 4 5 6
Number of Clusters (K)
Calcium signal change upon behavior: ± 1s
Mean Activity Difference
0.4 0.3 0.2 0.1 0 -0.1 -0.2 -0.3 -0.4
Forward Stop Ipsilateral Contralateral
Cluster Proportions
Proportions (%)
100 80 60 40 20 0
59% 41%
15% 85%
Baseline Parkinson
Cluster ID
Cluster 1
Cluster 2

C
PV Clusters
Cluster 1 Cluster 2
Calcium Trace: ± 2s
Forward
Normalized F
1.2 1.1 1 0.9 0.8 0.7 0.6 0.5 0.4
-2 0 2
Time (s)
Stop
Normalized F
0.7 0.6 0.5 0.4 0.3 0.2 0.1 0 -0.1 -0.2
-2 0 2
Time (s)
Ipsilateral
Normalized F
1.1 1 0.9 0.8 0.7 0.6 0.5 0.4 0.3 0.2
-2 0 2
Time (s)
Contralateral
Normalized F
1.2 1.1 1 0.9 0.8 0.7 0.6 0.5 0.4 0.3
-2 0 2
Time (s)
Mean silhouette scores
Mean Silhouette
0.48 0.46 0.44 0.42 0.4
2 3 4 5 6
Number of Clusters (K)
Calcium signal change upon behavior: ± 1s
Mean Activity Difference
0.4 0.3 0.2 0.1 0 -0.1 -0.2 -0.3 -0.4 -0.5 -0.6 -0.7
Forward Stop Ipsilateral Contralateral
Cluster Proportions
Proportions (%)
100 80 60 40 20 0
31% 69%
50% 50%
Baseline Parkinson
Cluster ID
Cluster 1
Cluster 2

D
D1 Clusters
Cluster 1 Cluster 2 Cluster 3
Calcium Trace: ± 2s
Forward
Normalized F
0.5 0.4 0.3 0.2 0.1 0
-2 0 2
Time (s)
Stop
Normalized F
0.2 0.1 0 -0.1 -0.2
-2 0 2
Time (s)
Ipsilateral
Normalized F
0.4 0.3 0.2 0.1 0 -0.1
-2 0 2
Time (s)
Contralateral
Normalized F
0.8 0.7 0.6 0.5 0.4 0.3 0.2 0.1 0 -0.1
-2 0 2
Time (s)
Mean silhouette scores
Mean Silhouette
0.4 0.35 0.3
2 3 4 5 6
Number of Clusters (K)
Calcium signal change upon behavior: ± 1s
Mean Activity Difference
0.6 0.5 0.4 0.3 0.2 0.1 0 -0.1 -0.2 -0.3 -0.4
Forward Stop Ipsilateral Contralateral
Cluster Proportions
Proportions (%)
100 80 60 40 20 0
33% 41% 26%
24% 56% 20%
Baseline Parkinson
Cluster ID
Cluster 1
Cluster 2
Cluster 3

E
A2a Clusters
Cluster 1 Cluster 2 Cluster 3
Calcium Trace: ± 2s
Forward
Normalized F
0.5 0.4 0.3 0.2 0.1 0
-2 0 2
Time (s)
Stop
Normalized F
0.2 0.1 0 -0.1
-2 0 2
Time (s)
Ipsilateral
Normalized F
0.8 0.7 0.6 0.5 0.4 0.3 0.2 0.1 0
-2 0 2
Time (s)
Contralateral
Normalized F
0.8 0.7 0.6 0.5 0.4 0.3 0.2 0.1 0 -0.1
-2 0 2
Time (s)
Mean silhouette scores
Mean Silhouette
0.34 0.32 0.3 0.28 0.26
2 3 4 5 6
Number of Clusters (K)
Calcium signal change upon behavior: ± 1s
Mean Activity Difference
0.6 0.5 0.4 0.3 0.2 0.1 0 -0.1 -0.2 -0.3 -0.4
Forward Stop Ipsilateral Contralateral
Cluster Proportions
Proportions (%)
100 80 60 40 20 0
41% 40% 19%
33% 45% 23%
Baseline Parkinson
Cluster ID
Cluster 1
Cluster 2
Cluster 3

**Supplementary Figure 4.** Neural activity patterns around behavior events in the baseline and parkinsonian states. **A**, Schematic of the clustering procedure. For each neuron, calcium activity was aligned to the onset of forward locomotion, stop, ipsilateral turn and contralateral turn. Event-related activity changes were calculated by subtracting mean pre-onset activity from mean post-onset activity for each behavior, generating a four-dimensional response vector for each neuron. Neurons were then grouped by k-means clustering, and cluster structure was visualized using t-distributed stochastic neighbor embedding (t-SNE). **B-E**, Functional clustering of ChAT (B), PV (C), D1 (D) and A2a (E) neurons. The t-SNE plot shows neuronal clusters. Mean peri-event calcium traces for each cluster are shown for forward locomotion, stop, ipsilateral turn and contralateral turn, with shaded areas indicating the s.e.m. The mean silhouette scores from $k = 2$ to 6. Bar plots summarize cluster-specific changes in calcium activity following behavioral onset. Stacked bars show the proportions of neurons assigned to each cluster under baseline and parkinsonian state.

**Supplementary Figure 5.**

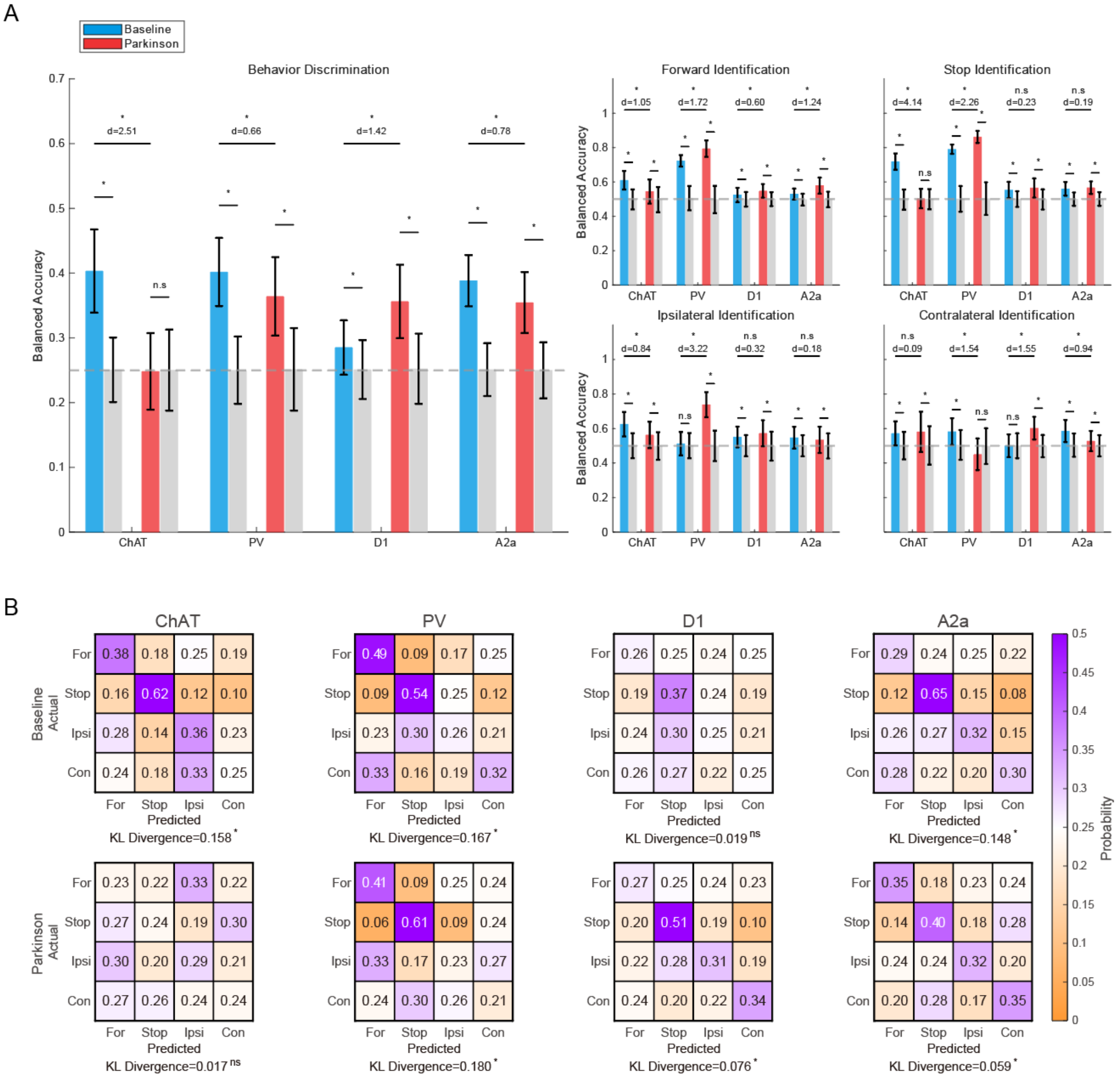



**Supplementary Figure 5.** Decoding analysis using neurons recorded in both baseline and parkinsonian states **A,** Decoder performance of each cell type and experimental group using longitudinally tracked neurons. The left panel shows behavior discrimination decoding, and the right panels show behavior identification decoding for forward locomotion, stop, ipsilateral turn, and contralateral turn. Blue and red bars indicate baseline and parkinsonian states, respectively. Gray bars indicate decoding performance obtained using label-shuffled data, and gray horizontal lines indicate theoretical chance levels (0.25 for behavior discrimination and 0.5 for behavior identification). Data are presented as mean ± s.d. **B**, Confusion matrices from behavior discrimination decoding in baseline and parkinsonian states. Rows represent actual behaviors and columns represent predicted behaviors. Values indicate the decoder's prediction probabilities for each actual behavior. For, forward locomotion; Ipsi, ipsilateral turn; Con, contralateral turn; KL divergence, Kullback–Leibler divergence; ns, nonsignificant. $*P < 0.05$.

#### Supplementary Figure 6.

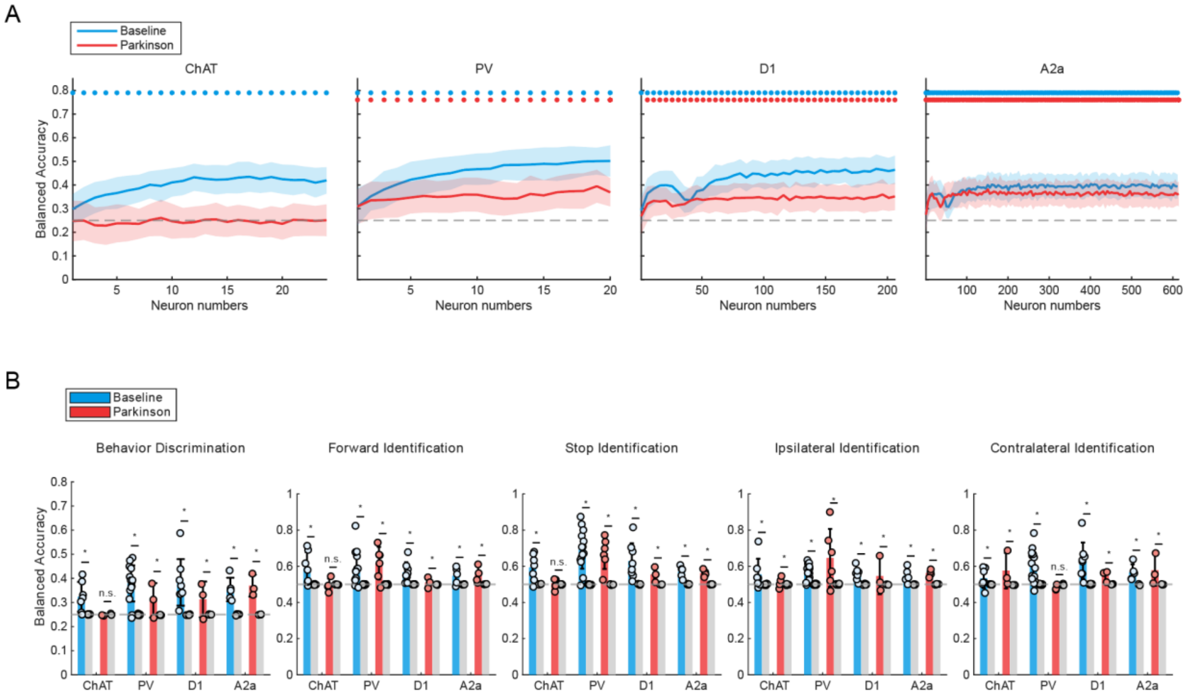

**Supplementary Figure 6.** Sensitivity analyses on pseudopopulation decoding findings. **A,** Accuracies of behavior discrimination decoding under different population sizes. Maximal population sizes were determined as the total number of neurons recorded in the parkinsonian state. The significance was evaluated by comparing the decoding performance at each neuron number against the theoretical chance level (0.25), followed by Bonferroni correction. **B**, Decoding analysis performed without pseudopopulation construction. Each dot on the bars represents the average decoding performance of each experiment session. $N = 7$ for ChAT baseline state, $N = 4$ for ChAT parkinsonian state, $N = 14$ for PV baseline state, $N = 6$ for PV parkinsonian state, $N = 8$ for D1 baseline state, $N = 3$ for D1 parkinsonian state, $N = 5$ for A2a baseline state, $N = 4$ for A2a parkinsonian state. All recorded neurons were used for the construction of linear decoders. Gray bars indicate decoding performance when using label-shuffled data, and gray lines indicate theoretical chance level (0.25 for behavior discrimination, 0.5 for behavior identification). The data are presented as mean ± s.d. $*P < 0.05$.

**Supplementary Figure 7.**

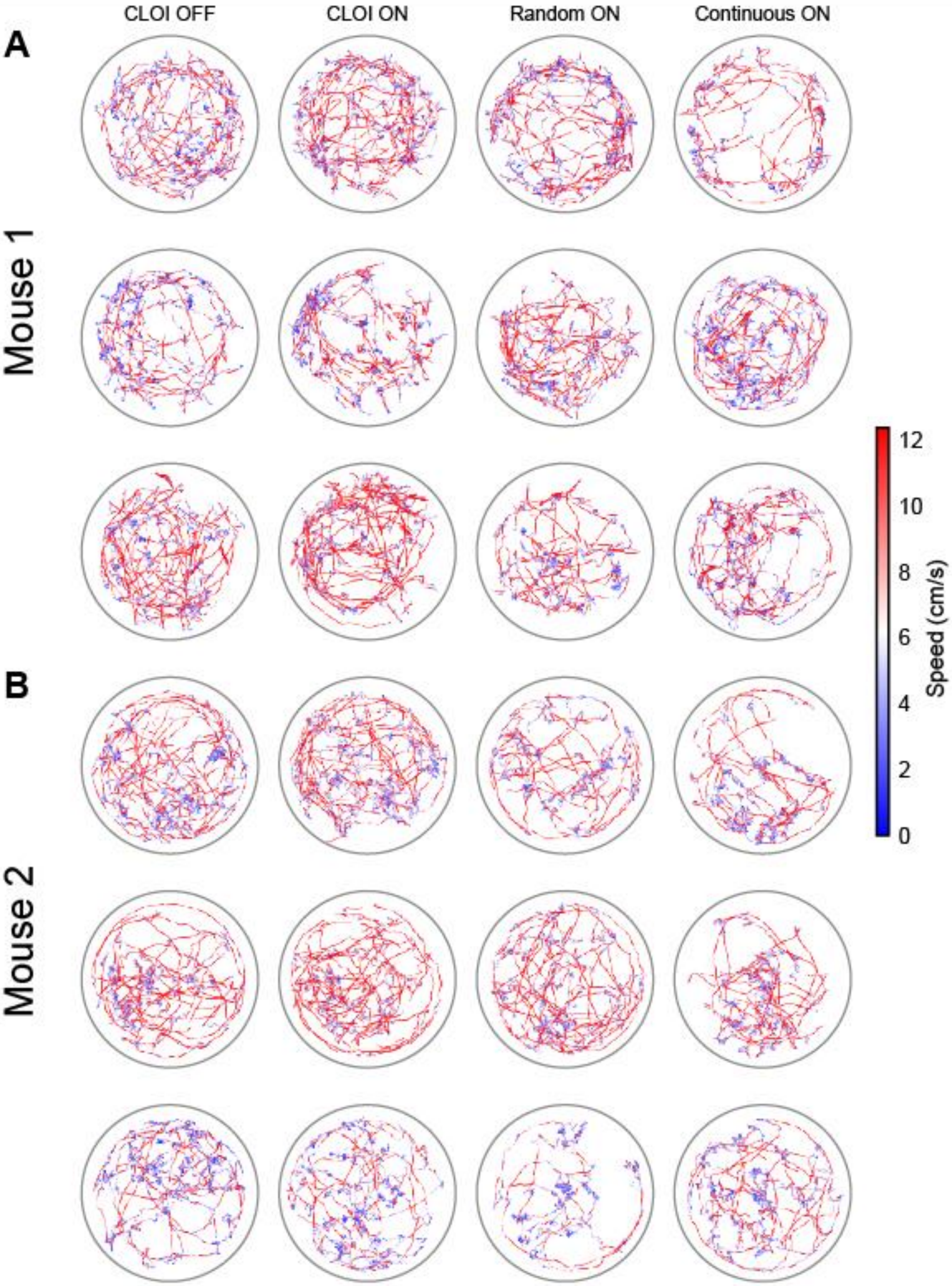

CLOI OFF
CLOI ON
Random ON
Continuous ON
A
Mouse 1
B
Mouse 2
12
10
8
6
4
2
0
Speed (cm/s)

**Supplementary Figure 7.** Speed-coded open-field trajectories in representative parkinsonian mice. Movement trajectories from two representative mice (**A**, mouse 1; **B**, mouse 2), color-coded by instantaneous running speed (blue, slow; white, the path-length-weighted median speed; red, fast; color bar in cm/s). For each mouse, the four columns show laser-OFF (CLOI OFF), CLOI-ON, random-ON and continuous-ON minisessions, and the three rows show three separate sessions. Trajectories are denser and faster (more red) during CLOI-ON minisessions than during laser-OFF, random-ON or continuous-ON minisessions, complementing the example in Figure 5F.

**Supplementary Figure 8.**

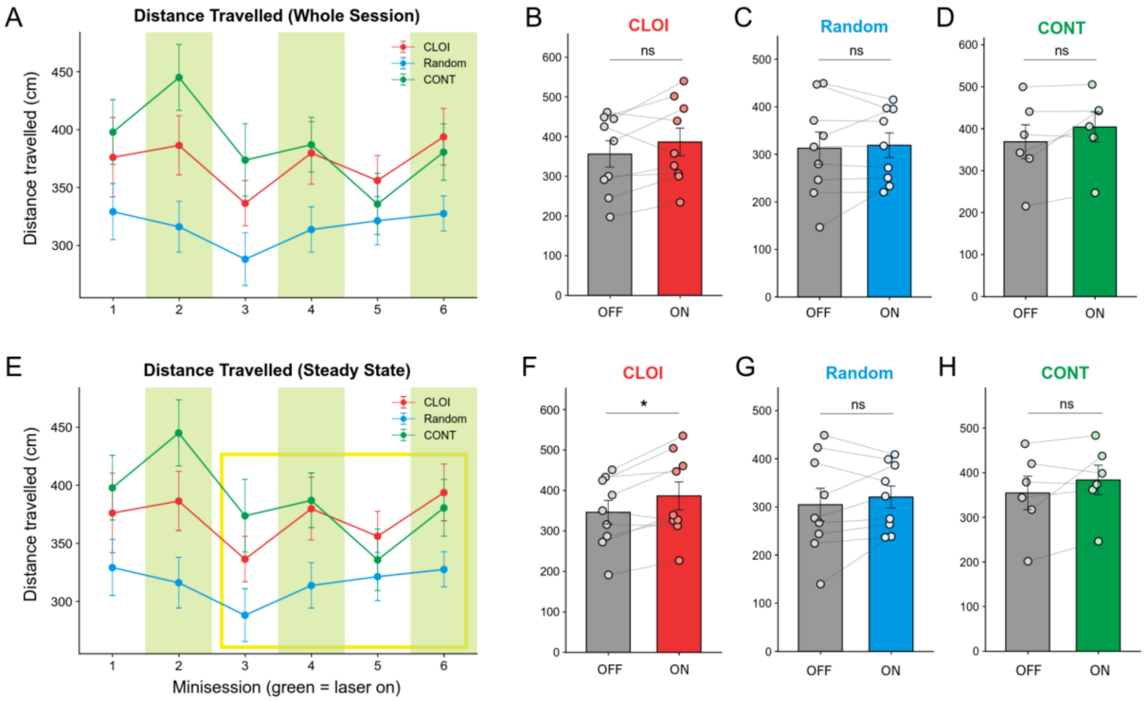

**Supplementary Figure 8.** Distance traveled in the parkinsonian state: whole-session and later-pair analyses. **A-D,** Whole-session contrast (laser OFF = minisessions 1, 3, 5; ON = 2, 4, 6). **A**, Per-minisession time course (mean ± s.e.m.) for CLOI (red), random (blue) and continuous (green); green shading marks laser-ON minisessions. **B-D**, Laser-OFF versus laser-ON distance for CLOI (**B**), random (**C**) and continuous (**D**); bars are group mean ± s.e.m. and connected circles are individual mice. **E-H**, Later-pair contrast (minisessions 3-6; laser OFF = minisessions 3, 5; ON = 4, 6), same layout: time course (**E**) and laser-OFF versus laser-ON contrasts for CLOI (**F**), random (**G**) and continuous (**H**). CLOI increased distance in the later pair contrast (**F**) but not in the whole session; random and continuous inhibition did not change distance. Data are mean ± s.e.m. Laser-OFF versus laser-ON comparisons used two-sided paired *t*-tests with Benjamini-Hochberg FDR correction across the three protocols within each measure. $n = 9$ mice (CLOI, random), $n = 6$ (continuous). *$P < 0.05$, **$P < 0.01$, ***$P < 0.001$, ****$P < 0.0001$.

**Supplementary Figure 9.**

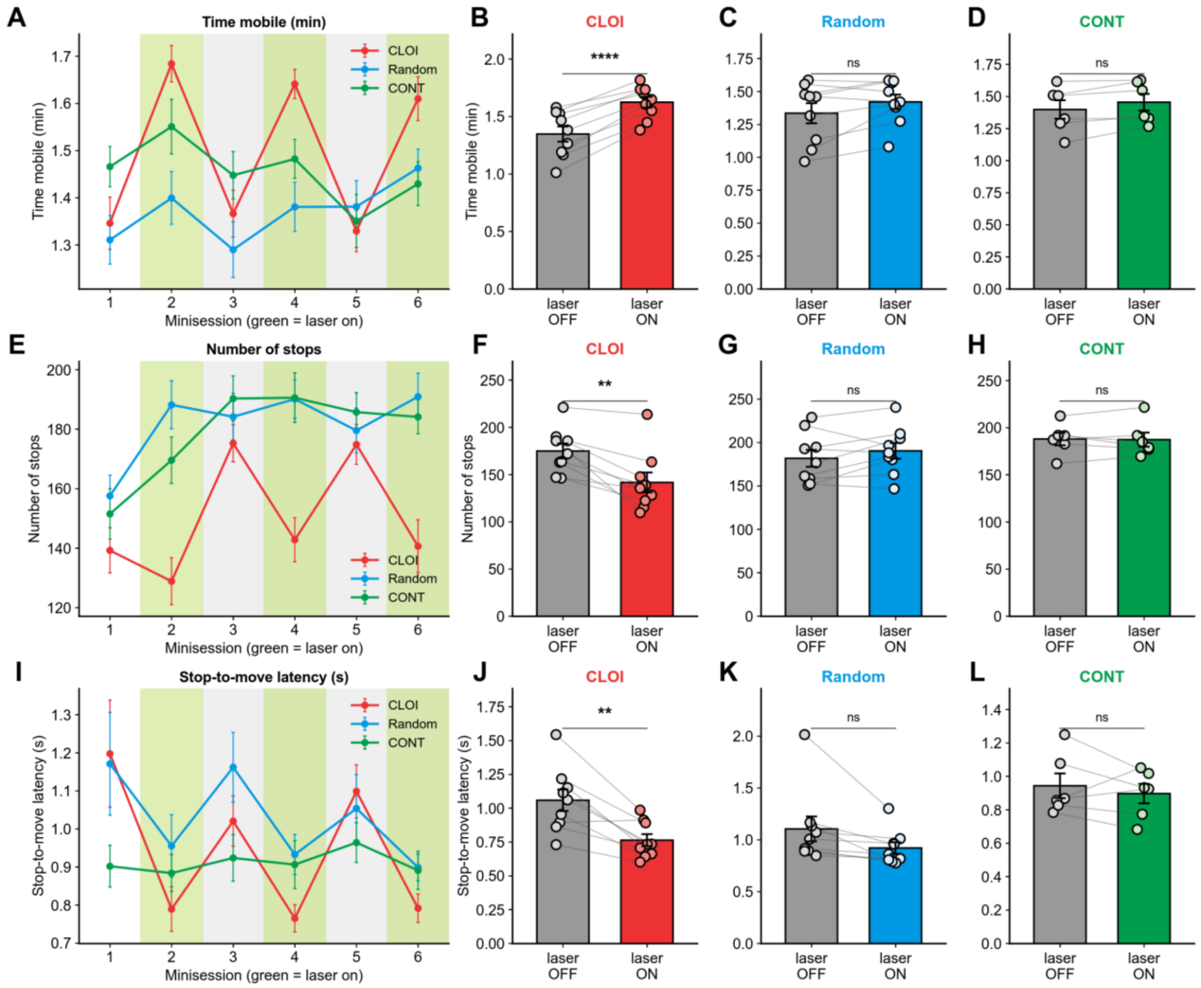


**Supplementary Figure 9.** Later-pair contrast (minisessions 3–6) in the parkinsonian state. The three main-figure measures re-analyzed on the second and third OFF to ON pairs (laser OFF = minisessions 3, 5; ON = 4, 6), excluding the first pair (minisessions 1–2). **A–D,** Time mobile: per-minisession time course **(A)** and laser-OFF versus laser-ON contrasts for CLOI **(B)**, random **(C)** and continuous inhibition **(D)**. **E–H,** Number of stops: time course **(E)** and contrasts **(F–H)**. **I–L,** Stop-to-move latency: time course **(I)** and contrasts **(J–L)**. With the first pair excluded, only CLOI remained significant, time mobile **(B)**, number of stops **(F)** and stop-to-move latency **(J)**, whereas the whole-session effects of random inhibition on stop number **(G)** and latency **(K)** were no longer significant and continuous inhibition had no effect, confirming that the closed-loop benefit is specific to stop-locked inhibition. Time courses show CLOI (red), random (blue) and continuous (green), mean ± s.e.m., with laser-ON minisessions shaded; bars are group mean ± s.e.m. and connected circles are individual mice. Laser-OFF versus laser-ON comparisons used two-sided paired t-tests with Benjamini–Hochberg FDR correction across the three protocols within each measure. $n = 9$ mice (CLOI, random), $n = 6$ (continuous). $*P < 0.05$, $**P < 0.01$, $***P < 0.001$, $****P < 0.0001$.

**Supplementary Video 1.**

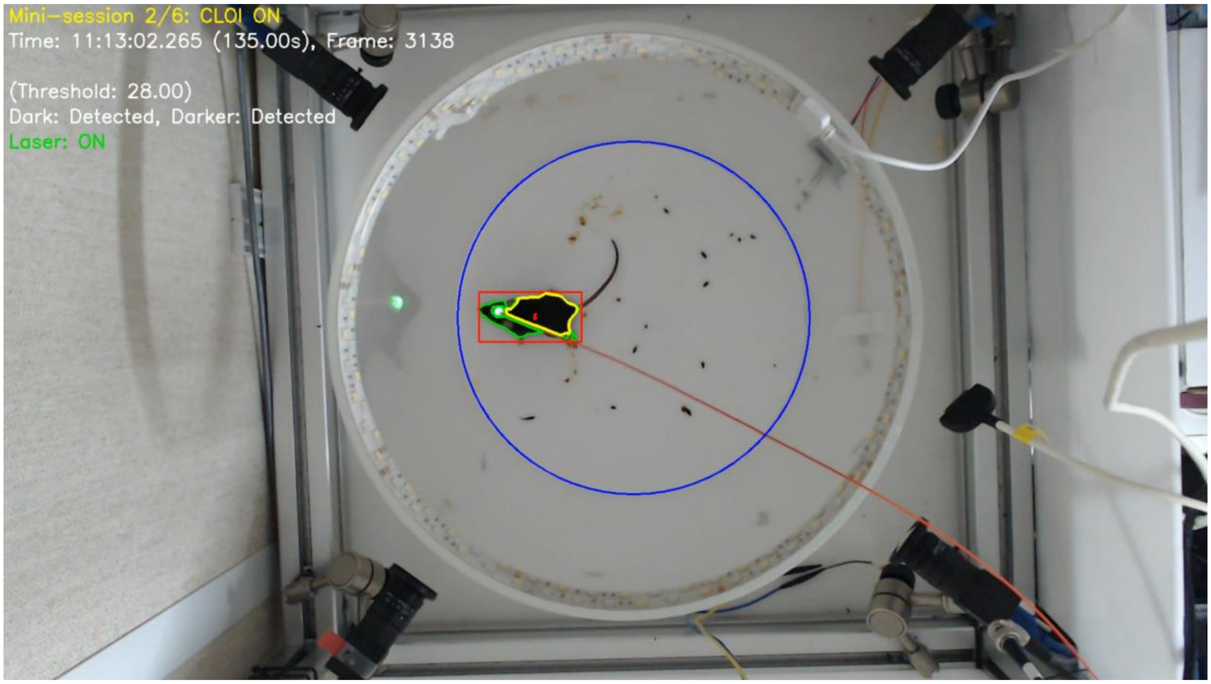


**Supplementary Video 1.** Real-time closed-loop stop detection and laser triggering. Representative 70-s clip from the overhead camera during a CLOI session in a parkinsonian mouse, spanning laser-OFF and laser-ON minisessions. Overlays show the detected body contour (yellow) and bounding box (red), the tracking region (blue circle), and the current minisession and laser state (top left).

#### SUPPLEMENTARY METHODS

Detailed histological procedures and full analysis protocols are provided below. Methods shared with the main text are expanded here where additional technical detail supports reproducibility.

#### Histology

After the behavioral experiments were completed, mice were deeply anesthetized with ketamine as described in the surgical procedures and transcardially perfused with saline followed by 4% paraformaldehyde (T & I. BPP-9004). Following perfusion, heads were removed and post-fixed in 4% paraformaldehyde at 4 °C overnight. Brains were subsequently extracted from the skull and transferred to 30% sucrose for cryoprotection. Cryoprotected brains were sectioned coronally on a cryostat (Leica Biosystems, CM3050) at a thickness of 40 μm. Sections were washed in PBS, permeabilized in 0.5% Triton X-100 in PBS, and blocked in 1% BSA with 0.2% Triton X-100 in PBS. With primary antibody against tyrosine hydroxylase (TH; Millipore, Ab152, dilution 1:1000), sections were incubated overnight at 4 °C. After washing in 0.2% Triton X-100 in PBS, sections were incubated with fluorophore-conjugated secondary antibodies for 1 h at room temperature. After subsequent washes, sections were mounted onto glass slides, covered with Vectashield mounting medium containing 4’,6-diamidino-2-phenylindole (DAPI) (Vector Laboratories), to visualize cell nuclei, and overlaid with a coverslip. Images of viral expression and lens placement were verified using an Axio Scan 7 (Zeiss), confirming that all mice had the adequate localization of the lens in the dorsal striatum. For CLOI mice, NpHR3.0 fluorescence and the fiber tract were used to confirm opsin expression and fiber placement, respectively.

#### Longitudinal tracking of individual neurons

To identify neurons recorded across baseline and parkinsonian sessions, different cell-tracking approaches were used depending on the cell type. For D1- and A2a-SPNs, longitudinal cell registration was performed using the longitudinal tracking function in the Inscopix Data Processing Software (IDPS; Inscopix). For ChAT and PV interneurons, longitudinal tracking was performed manually by directly comparing the spatial locations and shapes of neuronal regions of interest (ROIs) between baseline and parkinsonian imaging sessions. Neurons with matching ROI footprints across the two sessions were identified as the same neurons and included in the longitudinal analyses.

#### Neuronal activity clustering around motor behaviors

To characterize activities of dorsal striatal neurons around motor behaviors and compare neuronal activity patterns between experimental groups (baseline and parkinsonian state), we clustered the neurons by performing k-means clustering on their calcium fluorescence signals. We focused on the four motor behaviors defined earlier: forward locomotion, stop, ipsilateral, and contralateral turn. The overall analysis was restricted to experiment sessions in which animals performed all four motor behaviors. After z-score normalizing each neuron’s calcium signal, we extracted and averaged signals around motor behavior onsets identified using the behavior clustering protocol described earlier. For each motor behavior, a scalar value ($\Delta$) was calculated by subtracting the mean signal during the pre-onset period ($t=-1$ to $0$s) from that during the post-onset period ($t=0$ to $1$s)

$$\Delta = \text{Mean normalized Ca signal (0 to 1s)} - \text{Mean normalized Ca signal (-1 to 0s)}$$

The values from all four motor behaviors were then joined into a four-dimensional feature vector representing each neuron. To identify distinct clusters of neuronal activities around motor behaviors, neurons were pooled from both baseline and parkinsonian states and were subjected to k-means clustering. The algorithm was repeated 100 times with random initiations to avoid local minima, and the cluster with the smallest sum of point-to-centroid distances was finally selected. Euclidean distance was used to calculate distances. Mean silhouette score was calculated by varying cluster numbers (k) from 2 to 6, and the optimal cluster number was chosen as the one that maximized the mean silhouette score. Following cluster identification, we calculated cluster proportions in the baseline and parkinsonian states and sought whether there was a significant difference between the two groups. Neurons from different cell types were clustered separately. For analytical purposes, we named the clusters according to their differences of signal change values between forward locomotion and stop behavior.

#### Neural decoding analysis

We performed Linear Discriminant Analysis (LDA) and evaluated whether behavior information could be decoded from the population activity of dorsal striatal neurons. We focused on the four motor behaviors defined earlier: forward locomotion, stop, ipsilateral, and contralateral turn. Two different decoding tasks were performed for each cell type and experimental group (baseline and parkinsonian state): (1) behavior discrimination, a multiclass classification distinguishing among the four motor behaviors, and (2) behavior identification, a binary classification distinguishing each motor behavior from random timepoints throughout behavior sessions. Analysis was restricted to sessions in which animals performed all four behaviors.

To control for variations in recorded neuron counts across sessions, we pooled all neurons from sessions of each cell type and experimental groups, and generated pseudopopulations with fixed numbers of neurons (N) and behavior events (E).[38,39] The neuron count of pseudopopulation (N) was determined as the average neuron count across all sessions of each cell type, ensuring that the baseline and Parkinson groups of the same cell type used identical neuron counts for pseudopopulation construction. The event count (E) was determined separately for each behavior, cell type, and experimental group based on their respective mean event frequencies. For behavior identification decoding, 1,000 timepoints ($E=1000$) were randomly selected within the sessions of respective neurons.

For each behavior event, neural activities around behavior onsets were converted into a scalar value ($\Delta$) calculated as the difference between post-onset (t=0 to 1s) and pre-onset (t=-1 to 0s) calcium signals.

$$\Delta = \text{Mean normalized Ca signal (0 to 1s)} - \text{Mean normalized Ca signal (-1 to 0s)}$$

After signal conversion, we randomly selected N-numbers of neurons and sampled E-numbers of neural activities with replacement for each selected neuron, thereby constructing an $N \times E$ matrix for each motor behavior.

Decoding accuracy was assessed using two-fold cross-validation. To prevent distinct folds sharing the same neural activity data, we divided the whole behavior event data of selected neurons into two mutually exclusive pools before data sampling, and the two folds were independently sampled from these separate pools. During decoder training, training set sizes were balanced via undersampling to match the smallest event count among the classes. Decoding performance was quantified as the mean balanced accuracy over 100 iterations, in which the decoder was trained and tested by different pseudopopulations. Decoding was conducted separately for baseline and Parkinson groups and their decoding performances were compared. Furthermore, to compare the decoding performance with chance level accuracy, we trained the decoder with label-shuffled training sets and generated null distributions of decoding performance through 1,000 iterations. We obtained a distribution of mean accuracies by bootstrapping from a pooled distribution of original and shuffled results, which was then used to calculate the empirical p-value of the original mean accuracy. The Kullback-Leibler (KL) divergence of confusion matrices from behavior discrimination analysis was calculated using a theoretical chance level matrix (4-by-4 matrix whose elements are uniformly 0.25), and its empirical p-value was calculated from the distribution of KL divergences from shuffled results.

$$\text{KL Divergence} = Ei\ [\Sigma j\ Pij * \log (Pij / 0.25)]$$

($Pij$ = probability of the decoder to choose the behavior $j$ for the answer $i$)

#### Closed-loop optogenetic inhibition (CLOI) behavioral analysis

For every minisession we computed time mobile (min), defined as the total time scored as Move; number of stops, defined as the number of uninterrupted runs of the Stop label, including runs of a single frame; stop-to-move latency (s), defined as the mean duration of the Stop runs of at least 0.5 s in that minisession; distance traveled (cm) was computed from the tracked position as an additional measure and is reported in Supplementary Figure 8.

In all sessions, the first two minisessions carried an initial, laser-independent increase in the number of stops that was present under all protocols (comparing the laser-OFF minisessions, stop counts were significantly lower in minisession 1 than in minisession 3 under CLOI, random and continuous protocols; per-mouse paired $p = 0.0005$, 0.021 and 0.0002, respectively). Therefore, two contrasts were evaluated: a whole-session contrast (ON = mean of minisessions 2, 4, 6; OFF = mean of 1, 3, 5; Figure 5) and a later-pair contrast restricted to minisessions 3–6, i.e., the second and third OFF-to-ON pairs (ON = mean of 4, 6; OFF = mean of 3, 5; Supplementary Figures 8 and 9). OFF and ON were compared by a two-sided paired t-test, and the p-values were corrected by the Benjamini–Hochberg FDR procedure within each three-test family (the three protocols of one measure). CLOI and random, $n = 9$ mice; continuous, $n = 6$ mice.

For the survival analysis (Figure 5U), immobility bouts were the uninterrupted runs of the Stop label within a minisession, with duration taken as the sum of the frame durations and bouts still ongoing at the end of a minisession treated as right-censored. Only bouts of at least 0.5 s were analyzed, because shorter label runs are not resolved at the effective frame interval. Laser-ON and laser-OFF bouts were compared by Kaplan-Meier estimation with the log-rank test and by two-sided paired t-tests on per-mouse median bout durations.

To test whether the closed-loop effect tracks the laser in time, each frame was scored as mobile (1) or immobile (0) and the mean percentage of time mobile was computed in 0.5-s bins over a ±3-s window aligned to the laser OFF-to-ON minisession transition, averaged over the three transitions and the three sessions of each mouse (Figure 5L). Protocols were compared bin by bin with two-sided paired t-tests (CLOI versus random, $n = 9$ mice; CLOI versus continuous, $n = 6$ mice that received all three protocols).

For the pulse-level analysis (Figure 5G, V), laser ON intervals were read from the laser log. In each random session the number of pulses equaled that of the same animal’s preceding CLOI session (average 158 pulses per session). The behavioral state of each pulse was taken from the tracker label of the frame on which the pulse began and classified as stopped or moving. For pulses beginning during a stop the outcome was whether a Move label occurred within 1 s of pulse onset, and for pulses beginning during movement the outcome was whether no Stop onset occurred within 1 s. Each session’s ON-minisession pulse train was copied into the preceding OFF minisession after a random time shift, giving an imaginary laser with identical pulse count, duration and interval structure but no light. The same outcomes were computed for 200 such trains per session and averaged, and real and imaginary values were compared across mice with two-sided paired t-tests.

#### Statistical Analysis

Statistical analyses were performed using MATLAB (R2022b; MathWorks, Natick, MA, USA) and Python (v3.13.14; utilizing the NumPy, pandas, SciPy, and statsmodels packages). Data are presented as mean ± s.e.m. unless otherwise indicated, and statistical significance was defined as $P < 0.05$.

For single-variable behavioral and baseline neural parameters, differences between baseline and parkinsonian states were assessed using two-tailed paired t-tests (Figures 1 and 2). Changes in the proportions of functional clusters between states were evaluated using Chi-squared tests, with effect sizes quantified using Cramer's V (Supplementary Figure 4B-E).

For population decoding analyses (Figures 3, 4, and Supplementary Figure 5, 6), statistical significance was assessed using non-parametric resampling methods. To determine whether decoding performance exceeded chance level, the observed mean balanced accuracy and KL divergence were compared with null distributions generated from label-shuffled data using bootstrap resampling

(100,000 iterations) in one-sided tests. Differences in decoding performance between baseline and parkinsonian states were assessed using permutation tests (100,000 iterations), in which pooled data from both states were randomly reassigned into two groups to generate null distributions of performance differences. Observed differences were evaluated using two-sided tests, and effect sizes were quantified using Cohen's d. To account for multiple testing across decoding analyses, P values were adjusted using the Bonferroni correction.

For closed-loop optogenetic experiments (Figure 5), within-session comparisons between laser-OFF and laser-ON minisessions were performed using two-tailed paired t-tests on per-mouse averages of time mobile, number of stops and stop-to-move latency. Multiple comparisons were controlled with the Benjamini–Hochberg false-discovery-rate (FDR) procedure, applied within each family of the three protocols (CLOI, random, continuous) for a given measure. Immobility-bout survival was compared by the log-rank test on pooled bouts and by two-tailed paired t-tests on per-mouse median bout durations. Pulse-level outcomes were compared with two-tailed paired t-tests on per-mouse values against the imaginary-laser reference. The bin-wise comparisons in the transition analysis were exploratory and were not corrected for multiple comparisons.

For Supplementary Figure 6A, decoding accuracies obtained with different numbers of neurons were compared against the theoretical chance level (0.25) using one-sample t-tests, with Bonferroni correction applied within each panel. For Supplementary Figure 6B, linear mixed-effects models (LMMs) were used to account for session-level variability. Comparisons between real and label-shuffled decoding performance were performed using one-sided tests while controlling for session identity as a random effect, whereas comparisons between baseline and parkinsonian states were performed using two-sided tests. Effect sizes for state comparisons were quantified using Cohen's d.
